# From Sequence to Mechanism: Interpretable Machine Learning and Multiscale Molecular Analysis of Spectral Tuning in Microbial Rhodopsins

**DOI:** 10.64898/2026.12.12.773608

**Authors:** Shubham Kumar Pandey, Aajinkya Naik, Jagdish Suresh Patel

## Abstract

Microbial rhodopsins are light-sensitive membrane proteins widely used in optogenetics and bioengineering. Their functional properties are largely determined by the absorption maximum (λ_max_), making accurate prediction and mechanistic understanding of spectral tuning essential for rational protein engineering. Experimental characterization of λ_max_ remains labor-intensive, whereas computational approaches such as molecular dynamics and hybrid quantum mechanics/molecular mechanics calculations are computationally demanding and difficult to scale. Although machine learning (ML) models have shown promise for λ_max_ prediction, the molecular mechanisms underlying ML-derived spectral determinants remain poorly understood. Here, we present an interpretable ML framework that combines sequence-based prediction with multiscale molecular analysis to identify residues associated with spectral tuning and investigate their molecular effects. Using a dataset of 878 microbial rhodopsin sequences, we evaluated multiple classical ML regressors. The best-performing XGBoost model achieved a test-set coefficient of determination (R^2^) of 0.91 and a mean absolute error of 6.5 nm. SHAP-based interpretation identified key chromophore-proximal residues associated with λ_max_ prediction and prioritized two experimentally characterized mutations for mechanistic investigation in *Krokinobacter* rhodopsin 2 (KR2): the blue-shifted G153V and red-shifted S254M variants. Molecular dynamics simulations revealed distinct local structural changes in the two mutants. S254M expands and hydrates the retinal-binding pocket, promoting a more planar retinal conformation. In contrast, G153V introduces local steric constraints that contribute to retinal distortion. Subsequent bond-length alternation analysis of the QM/MM-optimized structures revealed increased bond-length alternation in G153V, consistent with reduced π-conjugation, whereas S254M remained comparable to the wild type. Together, these results connect sequence-based predictions with structural and electronic changes associated with spectral tuning. The proposed framework provides a practical approach for prioritizing variants and investigating the molecular basis of spectral tuning in microbial rhodopsins, with potential applications in rational protein engineering.

**GRAPHICAL ABSTRACT:** 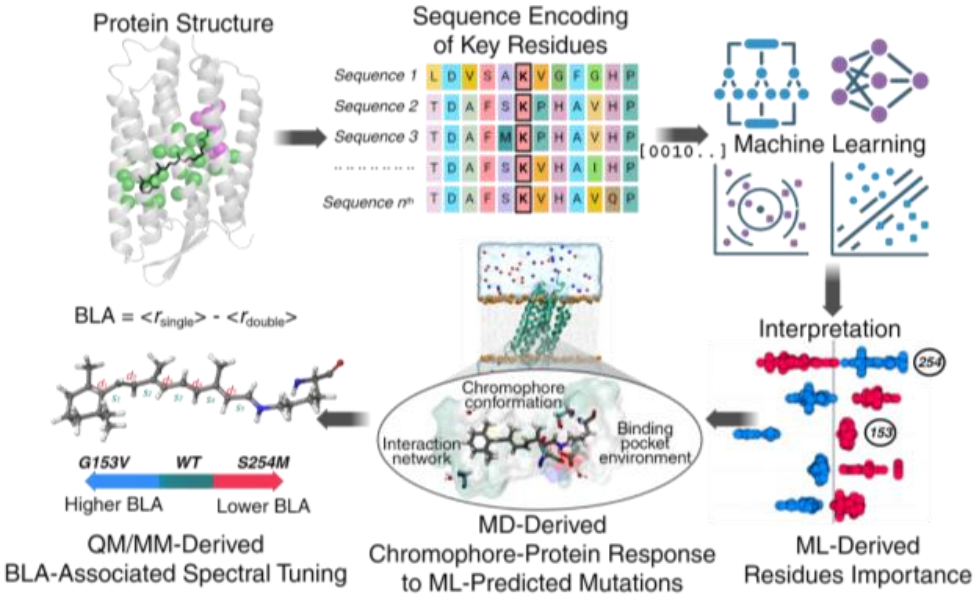

## INTRODUCTION

Microbial rhodopsins are light-sensitive membrane proteins that mediate diverse biological functions, including ion transport, phototaxis, and light-dependent signaling in certain microorganisms.^1,2^ Structurally, they share a seven-transmembrane-helix architecture with animal rhodopsins, which are responsible for vision and circadian rhythm regulation. These microbial opsins typically contain an all-*trans*-retinal chromophore covalently linked to a conserved lysine residue through a protonated Schiff base (PSB).^2,3^

The functional properties of microbial rhodopsins are largely determined by their absorption maximum (λ_max_), which defines the specific wavelength of light absorbed by the retinal chromophore and influences their utility in optogenetic and bioengineering applications. Spectral tuning of λ_max_ is governed by the conformation of the retinal chromophore and its local environment. Key factors include electrostatic interactions with counterions,^4^ chromophore planarity,^5^ and specific amino acid substitutions at functionally important positions within the retinal-binding pocket.^1,4,6,7^ A detailed understanding of these spectral-tuning mechanisms is essential for advancing the use of microbial rhodopsins in neuroscience, optogenetics, and protein-engineering applications.^8–10^ Spectral tuning therefore emerges from a hierarchy of coupled effects, in which sequence variations alter the local chromophore environment, modulate retinal structure and dynamics, and ultimately influence its electronic properties.

Despite their importance, experimental characterization of microbial rhodopsins remains challenging. These membrane proteins are tightly embedded within lipid bilayers, making their purification and spectroscopic determination of absorption maxima time-consuming and labor-intensive.^11–13^ Although some microbial rhodopsins have been experimentally characterized,^1,3^ current studies provide only a partial understanding of the sequence-structure-function relationships underlying spectral tuning. Consequently, systematic investigation of spectral shifts often requires the generation and characterization of large variant libraries using costly and experimentally demanding assays.^14^ Computational studies, including molecular dynamics (MD) simulations and hybrid quantum mechanics/molecular mechanics (QM/MM) approaches, have provided valuable atomic- and electronic-level insights into rhodopsin function.^15–17^ However, these methods are computationally expensive and are typically limited to a small number of systems.^4,17^ As a result, their application to large-scale screening and rational protein design remains challenging.

To overcome the limitations of experimental and physics-based approaches, researchers have developed sequence-based statistical and machine learning (ML) models to predict rhodopsin functional properties, including λ_max_. Early studies employing regularized linear regression and Bayesian frameworks demonstrated that amino acid sequence information can be used to predict absorption maxima in microbial rhodopsins and identify chromophore-proximal residues associated with spectral tuning.^14,18^ Subsequent studies extended sequence-based machine learning approaches to animal visual opsins^19,20^ and introduced structure-informed geometric deep learning architectures to improve λ_max_ prediction in microbial rhodopsins.^21^ Collectively, these studies established ML as a promising alternative for λ_max_ prediction and enabled the identification of residues statistically associated with spectral shifts.^14,20^ Reported experimentally measured λ_max_ values also vary with measurement conditions, which places a practical limit on predictive accuracy. More importantly, predictive accuracy alone does not reveal the molecular mechanisms by which specific residues influence spectral tuning.

Despite these advances, two major questions remain. First, the extent to which increasing model complexity improves λ_max_ prediction is unclear. Sequence-based, structure-based, and deep-learning predictors have shown prediction errors of comparable magnitudes,^14,18,21^ although differences in datasets and evaluation protocols limit direct comparisons across studies. This highlights the need for systematic evaluation of different machine learning algorithms using computationally inexpensive sequence representations, such as one-hot encoding, before adopting more complex representations. Second, while statistical attribution methods can identify residues associated with spectral tuning, they do not establish how specific amino acid substitutions alter the retinal environment, its conformation, or interaction networks that ultimately govern λ_max_.^19,22^ Establishing this connection requires testing whether ML-prioritized residues produce specific molecular-level changes that can explain the observed spectral shifts.

Here, we combine an interpretable sequence-based ML framework with atomistic simulations to connect residue-level predictions to molecular determinants of spectral tuning. The framework uses computationally efficient classical ML algorithms with one-hot encoded representations of chromophore-proximal residues and integrates SHAP (SHapley Additive exPlanations) analysis to quantify both the magnitude and direction of residue-level contributions to microbial rhodopsin λ_max_ predictions.^23,24^ We then test whether ML-prioritized substitutions produce specific changes in retinal conformation and its local environment using atomistic MD simulations and bond-length alternation analysis of QM/MM-optimized structures of *Krokinobacter eikastus* rhodopsin 2 (KR2), recently reclassified as *Dokdonia eikasta.* We report where this multiscale approach explains the observed spectral shifts and where it does not.

Together, these analyses link sequence variation to the structural and dynamical determinants of spectral tuning and provide a mechanistic framework for interpreting ML-derived residue importance. The results illustrate how sequence-based prediction can be combined with molecular simulation to investigate the basis of spectral shifts and prioritize variants for further experimental characterization.

## MATERIALS AND METHODS

We developed a machine learning (ML) framework to accurately predict the absorption maximum (λ_max_) of microbial rhodopsins using protein sequence information as input (**Figure 1**). The model focuses on the amino acid residues in the vicinity of the retinal chromophore in the reference structure, including 24 previously reported to influence λ_max_^14,18,21^ and nine additional chromophore-proximal positions. These residues were encoded using one-hot encoding, in which each feature indicates the presence or absence of a specific amino acid near the chromophore. To enable the interpretability of the model, we incorporated SHAP (SHapley Additive exPlanations) as a post-hoc explainability method to identify the magnitude and direction of individual residue contributions to λ_max_ predictions and generate mechanistic hypotheses about spectral tuning. The ML-derived insights were subsequently examined using atomistic MD simulations. Simulation trajectories were then analyzed to extract molecular-level structural and dynamical insights. This was followed by quantum mechanics/molecular mechanics (QM/MM) geometry optimization and bond-length alternation (BLA) analysis to characterize changes in the conjugation pattern of the retinal chromophore associated with spectral tuning.

**Figure 1.**
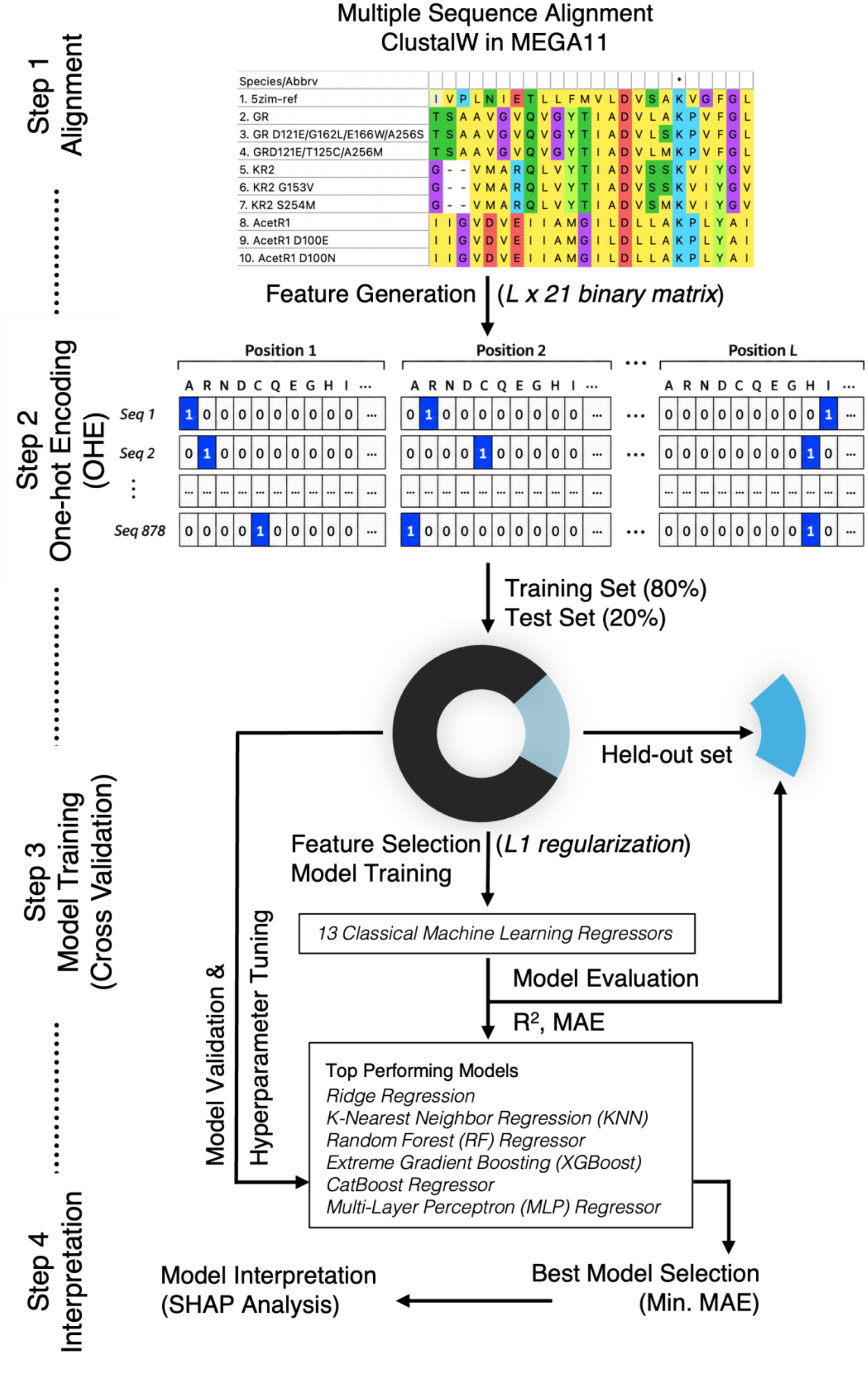
Machine learning framework for predicting the absorption maximum (λ_max_). The workflow comprises sequence alignment to identify chromophore-proximal residues, defined as those within 5 Å of the retinal chromophore in the reference structure; one-hot encoding of these residue positions to generate features; model training with multiple classical machine-learning regressors; and SHAP-based post-hoc explainability analysis to interpret the contribution of individual residues to predicted λ_max_ values.

### 1. Data Collection

We used an existing dataset comprising 884 microbial rhodopsin sequences from 75 wild-type (WT) families and their corresponding variants.^14,18^ The dataset included protein sequences, experimental methods used to determine the absorption maxima, and the resulting λ_max_ values (nm), along with a curated list of 24 amino acid positions surrounding the chromophore, identified using bacteriorhodopsin (BR) as the structural reference. To remove duplicate entries, we screened the dataset based on protein sequence identity and identified six redundant records, which were subsequently removed. The final, duplicate-free dataset consisted of 878 unique microbial rhodopsin sequences, with associated metadata including WT family identifiers, variant names, and corresponding λ_max_ values, which served as the target variable for ML model development.

### 2. Feature Generation

To identify amino acid residues within 5 Å of the retinal chromophore, we used the high-resolution (1.25 Å) X-ray crystal structure of bacteriorhodopsin (PDB ID: 5ZIM) from *Halobacterium salinarum* NRC-1^25,26^ as a structural reference. Transmembrane residues in this reference structure were aligned to all sequences in the dataset using multiple sequence alignment (MSA) performed with ClustalW as implemented in the MEGA11 program.^27,28^ Based on indexing relative to the reference BR structure, we extracted a total of 33 amino acid positions from each protein sequence. This set included 24 residues previously reported to have a significant influence on λ_max_ values,^14,18,21^ together with nine additional residues identified within 5 Å of the retinal chromophore in the reference structure (**Figure S1**).

Using in-house-developed code, available at https://github.com/Pateldrylab/interpretable-spectral-prediction/, the selected amino acid positions were converted into a one-hot encoding (OHE) representation for ML model training. In this scheme, each residue position was encoded as a binary vector of length 21, yielding an overall feature matrix of dimension *L* × 21, where L denotes the number of selected sites and each element *X* ∈ {0,1} indicates the presence or absence of a specific amino acid.^29^ The 21 tokens correspond to the 20 standard amino acids, with an additional token included to represent alignment gaps introduced during MSA. For the primary model training, the 24 previously reported residue positions were encoded into 504 sequence features (24 positions × 21 tokens). To evaluate the contribution of the nine additional residues, each was encoded in the same way and added individually to the features selected for the 24-residue model (baseline), giving nine separate evaluations.

The feature columns were named using the one-letter amino-acid code followed by the column index in the multiple sequence alignment, not by the residue number of any individual protein. For example, the feature “D205” denotes the presence of aspartate at alignment column 205, which corresponds to Asp85 in bacteriorhodopsin and to Asn112 in KR2.^30,31^ A complete mapping between alignment columns, bacteriorhodopsin numbering, and KR2 numbering for all 33 positions is provided in **Table S1**.

### 3. Feature Selection and Data Splitting

Feature processing was performed in the following order: (1) feature generation; (2) removal of zero-variance columns; (3) train/test splitting; (4) Lasso-based embedded feature selection fitted on the training partition only; (5) hyperparameter optimization by cross-validation within the training partition; and (6) a single evaluation on the held-out test set.

Zero-variance filtering was applied first to remove uninformative features, eliminating columns that were invariant across the dataset and reducing the dimensionality of the feature space.^32^ The resulting dataset was split into training and test sets using an 80:20 ratio^33,34^ with stratification based on the target λ_max_ values. To preserve coverage across the full spectral range, the minimum and maximum λ_max_ values were first assigned to the training set. The remaining data were then grouped into five λ_max_ quantile bins and split according to the specified proportions.

We employed an embedded feature selection approach based on Lasso (L1-regularized) regression combined with *k*-fold cross-validation (*k*=5) to optimize the regularization parameter (α) and select informative features.^35^ Feature selection and hyperparameter optimization were performed exclusively within the training partition. The resulting set of selected features was then applied unchanged to the held-out test set, which was used only for final model evaluation.

To evaluate the nine additional residues, the training and test sets and the features selected for the baseline model were kept unchanged. All 21 one-hot columns of each additional residue were appended to this feature set without applying zero-variance filtering or repeating feature selection, to assess the effect of each additional residue on predictive performance.

### 4. Model Training, Evaluation, and Interpretation

To predict λ_max_, we evaluated 13 classical machine learning regression algorithms implemented in scikit-learn (v1.7.1)^36^ and other ML libraries: linear regression, ridge regression, lasso regression, support vector regression (RBF kernel), k-nearest neighbor (KNN) regression, decision tree, random forest (RF), gradient boosting, AdaBoost, extreme gradient boosting (XGBoost), extra trees, CatBoost, and multilayer perceptron (MLP) regression (**Figure 1**).^35,37–43^ All models were implemented in Python (v3.12.11) and initially trained using default hyperparameters, as summarized in the Supporting Information (**Table S2**). Model performance was evaluated on a held-out 20% test set. All stochastic operations, including data splitting and model initialization, were performed using fixed random seeds to ensure reproducibility.

Model performance was evaluated using standard regression metrics on both the training and test sets. The coefficient of determination (R^2^) was used to assess goodness of fit, while the mean absolute error (MAE, in nm) was used to quantify prediction accuracy. These metrics were used to compare the performance of all 13 regression models.^44–46^

Based on initial model performance and diversity of their underlying learning principles, six models were selected for further optimization: ridge regression, RF, XGBoost, CatBoost, KNN, and MLP. Hyperparameter tuning was performed using grid search with five-fold cross-validation, while both five-fold and ten-fold cross-validation were used to assess model performance.^47^ During optimization, candidate hyperparameter configurations were evaluated using cross-validation folds within the training partition, and the model configuration yielding the lowest average MAE across folds was selected. For the best-performing model, two additional statistical measures were used to further assess the correlation between predicted and experimental λ_max_ values: the Pearson correlation coefficient (*r*), which captures linear correlation, and the Spearman rank correlation coefficient (*ρ*), which evaluates monotonic rank-based association.

To assess the contribution of the nine additional residues proximal to the chromophore (**Figure S1**), we performed a *reverse ablation* study, in which the 21 one-hot encoded features corresponding to each additional residue position were appended individually to a fixed baseline of 70 features selected from the 24 previously reported residue positions (24 + 1 residues per experiment).^18,21^ The six optimized models were retrained with the baseline-tuned hyperparameters and evaluated on the same cross-validation folds and held-out test set. A residue was considered to improve performance for a given model when it lowered the MAE on both the cross-validation and test sets.

To interpret model predictions and identify sequence-level determinants of spectral tuning, SHAP (SHapley Additive exPlanations) (v0.48.0) was applied to the best-performing model using the *TreeExplainer* algorithm.^23^ SHAP values were used to quantify the contribution of individual amino acid positions to λ_max_ predictions at both global and per-sample levels, providing hypothesis-level mechanistic insights into residue-specific effects on spectral tuning.

In addition to supervised training, an unsupervised analysis was also employed as a diagnostic tool to examine the organization and separability of microbial rhodopsin sequences within the feature space used to build the regression models. The analysis was conducted to investigate the shortcomings of the predictive model in specific λ_max_ regions where it produced nearly constant predictions despite variations in amino acid sequence and experimentally measured λ_max_ values. Limited separation of sequences with different λ_max_ values in the selected feature space may contribute to prediction difficulties in these spectral regions. We performed clustering analysis using the *k*-means algorithm implemented in scikit-learn, with *k* scanned from 1 to 10 and five clusters selected using the elbow criterion based on the within-cluster sum of squares (**Figure S2A**).^48^ Principal component analysis (PCA) was applied to project the high-dimensional feature space into two dimensions for visualization.^49,50^

### 5. Molecular Dynamics: System Preparation and Simulation

Based on the ML and SHAP analysis, the broad λ_max_ distribution and the abundance of *Krokinobacter eikastus* rhodopsin 2 (KR2) sequences in the dataset, we selected the wild-type (WT) and two single-point mutants (G153V and S254M) for molecular dynamics (MD) simulations. Together, these three systems represent distinct blue-, green-, and red-shifted λ_max_ values. The crystal structure of neutral-state KR2 from *Dokdonia eikasta* (PDB ID: 3X3C) was downloaded from the Protein Data Bank.^25,51^ UCSF Chimera (v1.17.3)^52^ was used to prepare two single-point mutants from the WT structure using its structure editing tool and rotamer library.

All three systems (WT, G153V, and S254M) were subsequently prepared using CHARMM-GUI^53–55^ and subjected to 1 μs classical atomistic MD simulations per replicate using GROMACS v2025.0.^56,57^ Simulations followed the protocol described by Patel *et al*.^58^ with two key modifications: (i) the use of a 1-palmitoyl-2-oleoyl-*sn*-glycero-3-phosphocholine (POPC) lipid bilayer and (ii) protonation states corresponding to pH 8, rather than those used in previous studies.^59,60^ These choices were made to provide a realistic phospholipid environment and an appropriate protonation state for amino acid residues in the KR2 structure (**Figure 2**). As with other parameters, CHARMM36 force field parameters were used for proteins and lipids, and the systems were solvated using the TIP3P water model, as described in the protocol.^61,62^ In addition, the pre-production protocol was modified by extending the energy minimization to 50,000 steps and increasing the total equilibration time to 5 ns.

**Figure 2.**
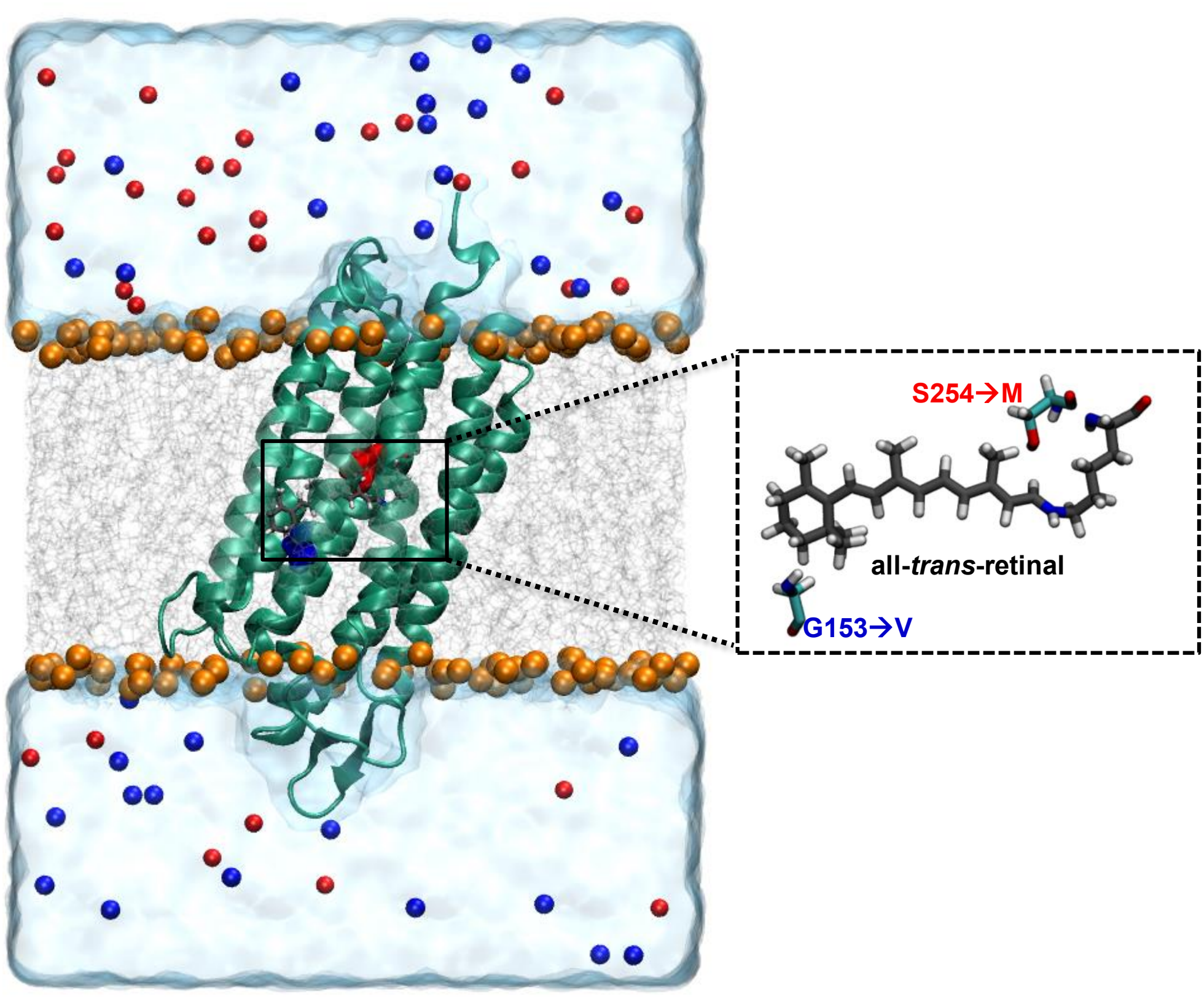
Representation of the wild-type KR2 rhodopsin simulation system. Rhodopsin protein is shown as green cartoon embedded in an explicit phospholipid bilayer (light grey, carbon atoms; orange, phosphorus atoms). The system is solvated in explicit water (light blue), with sodium (blue) and chloride (red) ions added to maintain charge neutrality. Zoomed-in inset highlights the all-*trans*-retinal (residue name LYR) chromophore and selected retinal-binding pocket residues identified using SHAP analysis, shown as sticks and surface representations, with the mutation sites labeled.

Three independent 1 μs production simulations with distinct initial-velocity seeds were performed for each system, providing 3 μs of aggregate sampling per system. Each replicate originated from the same prepared starting model but underwent a separate equilibration and production simulation. All simulations were conducted under isothermal-isobaric (NPT) conditions at 303.15 K and 1 bar using the v-rescale thermostat and the c-rescale barostat.^63,64^ Simulation coordinates were saved every 100 ps and subsequently subsampled at 1 ns intervals; 1,001 frames per 1 μs replicate, including the initial frame at 0 ns, were used for analysis.

Structural visualization was performed using PyMOL (v3.1.3) and VMD (v1.9).^65,66^ Global and local structural analyses were conducted using built-in GROMACS analysis tools (*gmx*) and the MDAnalysis (v2.9) Python package.^67^ Analyses were performed independently for each replicate using unsmoothed trajectory data. Running averages were used only for visualization, except for peak detection in torsional distributions, and results are reported as replicate-level means or as mean ± standard deviation (SD) across the three replicates, as indicated. The volume of the retinal-binding pocket was calculated using the ParKVFinder command-line tool in whole-protein mode without ligand-based cavity detection, using inner and outer probe radii of 1.4 and 4.0 Å, a grid spacing of 0.6 Å and a volume cutoff of 300 Å^3^.^68^ For each analyzed frame, the cavity with the largest volume was selected to represent the retinal-binding pocket, and its identity was assessed based on the presence of characteristic pocket-lining residue positions (113, 116, 215, 218 and 251). The hydration of the retinal-binding pocket was quantified by counting the oxygen atoms of water molecules within 5 Å of any heavy atom of the retinal-linked lysine. Hydrogen bonds between retinal’s Schiff base nitrogen and surrounding protein and water atoms within 5 Å were calculated using the VMD HBonds plugin, with a donor–acceptor distance cutoff of 3.5 Å and an angular cutoff of 30° from linearity. The total hydrogen-bond occupancy was calculated as the percentage of frames containing at least one hydrogen bond. Hydrophobic contacts between heavy atoms of the β-ionone ring and hydrophobic residues (Ala, Val, Leu, Ile, Met, Phe, Tyr, Trp, and Pro) were calculated using a distance cutoff of 3.5 Å. Contact occupancy was expressed as the percentage of frames in which a given residue satisfied the distance criterion. Periodic boundary conditions were considered in both hydration and hydrophobic-contact analyses. Torsional populations were calculated from the 5°-binned dihedral angle distributions. The dominant peaks were identified from the replicate-averaged distribution using a 15° circular moving average, applied only for peak detection, and a minimum peak prominence of 10% of the maximum frequency. The two populations were separated based on the minima along both arcs between the peaks, accounting for the periodic nature of dihedral angles. The relative population of each conformation was calculated from the unsmoothed distribution of each replicate, with counts in the boundary bins equally divided between the two populations.

### 6. Structural Optimization and Bond Length Alternation Analysis

Representative structures for QM/MM calculations were extracted from the MD trajectories using the GROMOS clustering algorithm, with backbone root-mean-square deviation (RMSD) as the distance metric and a 2 Å cutoff.^69,70^ Each of the nine trajectories (three independent replicates for each of WT, G153V, and S254M) was clustered separately. The central structure of each cluster, defined as the member with the smallest average RMSD to all other members, was selected as its representative. Because the number of clusters differed between trajectories, the number of representative structures varied among the three systems.

Prior to quantum-level geometry optimization, the QM/MM boundary was defined between the C_γ_ and C_β_ atoms of the retinal-linked lysine residue (LYR255), with hydrogen atoms used to cap the truncated bonds. The protonated Schiff base was maintained in its positively charged state. Maestro’s 3D builder was used to ensure the appropriate protonation state and formal charge (+1) of the Schiff-base nitrogen where required. The QM region comprised 59 atoms corresponding to the lysine-linked retinal chromophore (LYR), while the remaining protein, lipid bilayer, water molecules, and ions were treated at the MM level.

QM/MM geometry optimizations were performed following the protocol described by Wijesiri *et al*.,^71^ using QSite (Schrödinger Release 2025-3), with Jaguar 12.9 serving as the QM engine.^72^ The QM region was treated using the B3LYP functional and 6-31G* basis set.^71,73^ To characterize mutation-induced changes in retinal geometry, bond-length alternation (BLA) was computed from the optimized retinal structures as the difference between the average C–C single-bond and C=C double-bond lengths along the conjugated polyene chain. The calculation included five C–C bonds (C6–C7, C8–C9, C10–C11, C12–C13, and C14–C15) and five C=C bonds (C5=C6, C7=C8, C9=C10, C11=C12, and C13=C14); the C15=N⁺ Schiff-base bond was excluded. A local bond-length alternation at the protonated Schiff base (BLA_PSB_) was computed separately as the difference between the C14–C15 and C15=N⁺ bond lengths. For each system, BLA and BLA_PSB_ values were averaged over all representative structures and reported as mean ± standard deviation (SD) to three decimal places to capture subtle differences in bond lengths among the systems. Differences in mean BLA and BLA_PSB_ between WT and each mutant were assessed structure-wise using a two-sided Welch’s *t*-test^74^ implemented in SciPy (v1.15.3).^75^ Statistical significance was assessed at *p* < 0.05, with no adjustment for multiple comparisons.

## RESULTS

To develop an interpretable framework for predicting the absorption maximum (λ_max_) of microbial rhodopsins directly from amino acid sequences, we combined machine learning (ML), explainable artificial intelligence, molecular dynamics (MD) simulations, and quantum mechanics/molecular mechanics (QM/MM) calculations. The ML framework was designed to predict λ_max_ from sequence-derived features while identifying residue-specific determinants of spectral tuning through post hoc model interpretation. Key residues highlighted by the ML analysis were subsequently examined in a KR2 case study using atomistic MD simulations to characterize their structural and dynamical effects on the retinal binding pocket. Finally, QM/MM geometry optimization followed by bond-length alternation (BLA) analysis was performed to characterize mutation-induced changes in the retinal chromophore geometry and conjugation pattern. Together, these complementary approaches provide a multiscale mechanistic understanding of spectral tuning in microbial rhodopsins, linking sequence variation to structural and dynamical changes in the retinal-binding pocket and chromophore properties associated with shifts in λ_max_.

### 1. Dataset Characteristics and Feature Representation

We performed exploratory analysis of the microbial rhodopsin dataset that revealed substantial heterogeneity in both family representation and sequence characteristics. The distribution of samples across wild-type families was highly imbalanced, with a small number of families, including KR2, GR, GPR, and BR, contributing a disproportionately large number of variants, whereas most families were underrepresented with only one or two sequences (**Figure S3**). In addition, protein sequence lengths varied considerably across the dataset (**Figure S4**), reflecting the broad diversity of microbial rhodopsins.

Given this heterogeneity, we employed one-hot encoding (OHE) to represent amino acid identities at chromophore-proximal positions. OHE provides a computationally efficient and directly interpretable representation that preserves position-specific residue identity without imposing predefined physicochemical relationships among amino acids. Per-position physicochemical encoding represents a reasonable alternative and has been reported to provide comparable or, in some cases, improved predictive performance.^76,77^ OHE is particularly suitable for the present application, where spectral tuning is strongly influenced by amino acids surrounding the retinal chromophore.^14,18,20,21,58,78^

Analysis of the target variable revealed a nonuniform λ_max_ distribution, with the majority of data points clustered between 500 and 550 nm and relatively few data points at the spectral extremes (**Figure S5**), consistent with previous reports.^21^ To preserve coverage across the full spectral range, we implemented a stratified sampling strategy that ensured representation of extreme λ_max_ values in the training set while maintaining comparable λ_max_ distributions between the training and test sets (**Figure S6)**.^79^ These preprocessing steps provided an interpretable feature representation for subsequent model development.

### 2. Feature Selection, Model Optimization, and Predictive Performance

Feature filtering and selection reduced the dimensionality of the one-hot encoded feature space. Removal of zero-variance features reduced the original 504 features to 224, eliminating 280 features (55.6%). Subsequent embedded feature selection further reduced the feature set from 224 to 70 features. This reduction retained the most informative sequence features while improving model interpretability and reducing the risk of overfitting. To assess potential test-set information leakage, variance filtering was independently applied to the training set, retaining 207 rather than 224 features. The same 70 features were retained, confirming that the original variance filtering order did not alter the feature set used for model training.

The reduced feature set was used to train 13 regression models representing diverse algorithmic families (**Figure S7**). Following baseline evaluation with default hyperparameters, six models – Ridge, Random Forest, XGBoost, CatBoost, KNN, and MLP regression – were selected for further optimization based on predictive performance and methodological diversity. Hyperparameter tuning was performed using grid search with cross-validation, and the optimal parameter sets (**Table S3**) were selected based on the lowest average cross-validation MAE, providing robust performance across unseen validation splits.

Comparison of 5-fold and 10-fold cross-validation revealed minor differences in predictive performance (ΔMAE < 0.17 nm) across all six models (**Figure S8**). XGBoost and CatBoost achieved the lowest cross-validation MAE under both schemes (8.65 to 8.87 nm, R^2^ of 0.84 to 0.85), while Random Forest performed comparably with a slightly higher MAE. Because both cross-validation schemes yielded nearly identical R^2^ and MAE values, subsequent analyses were performed using 5-fold cross-validation to reduce computational cost.

The six optimized models were subsequently retrained using the full training dataset and evaluated on the held-out test set (**Figure S9)**. Among these six models, XGBoost achieved the highest predictive accuracy, yielding a test-set R^2^ of 0.91 and an MAE of 6.50 nm, which was comparable to its training-set performance (R^2^ = 0.93 and MAE = 5.47 nm). CatBoost and Random Forest followed closely, with test-set R^2^ values of 0.90 and 0.89 and MAEs of 6.84 and 7.11 nm, respectively. In contrast, Ridge regression exhibited the weakest performance, with an MAE of 8.96 nm, suggesting that a linear model may not fully capture the nonlinear sequence-spectral relationships present in the dataset. KNN and MLP regression showed intermediate performance, with test-set R^2^ values of 0.86 and 0.87 and MAEs of 7.95 and 7.51 nm, respectively. However, both models exhibited signs of overfitting, as the difference between training and test MAE was approximately 3.0 nm.

Overall, ensemble-based methods showed the strongest agreement with experimental λ_max_ values. In particular, the gradient boosting framework implemented in XGBoost provided the best balance between predictive accuracy and generalization, establishing it as the optimal model for subsequent interpretation and mechanistic analysis.

To evaluate whether the additional nine residues within 5 Å of the chromophore that were initially excluded from the baseline model carry additional spectral information, each was added individually to the baseline feature set **(Table S4, Figure S10)**. None improved the XGBoost baseline during cross-validation: its MAE increased for all nine residues by 0.03 to 0.11 nm, while its test-set MAE ranged from 6.49 to 6.61 nm, compared with 6.50 nm for the baseline. Across the six models, four of 54 residue and model combinations lowered both the cross-validation and test-set MAE, all for Ridge regression or Random Forest and each by less than 0.08 nm. These results indicate that the baseline model built on the 24 known spectral tuning residues already captures much of the predictive spectral information available from the chromophore binding pocket, and that the additional residues in this region add little or no predictive value.

### 3. Interpretable Machine Learning Reveals Sequence Determinants of Spectral Tuning

To identify the sequence features contributing to λ_max_ predictions, we applied SHAP analysis to our best-performing model, XGBoost. Using the *TreeExplainer* framework, SHAP values were computed for all features to quantify their contribution to individual predictions and assess their overall importance in the model. Features were subsequently ranked based on their mean absolute SHAP values, and the resulting importance profile is shown in **Figure 4**.

**Figure 3.**
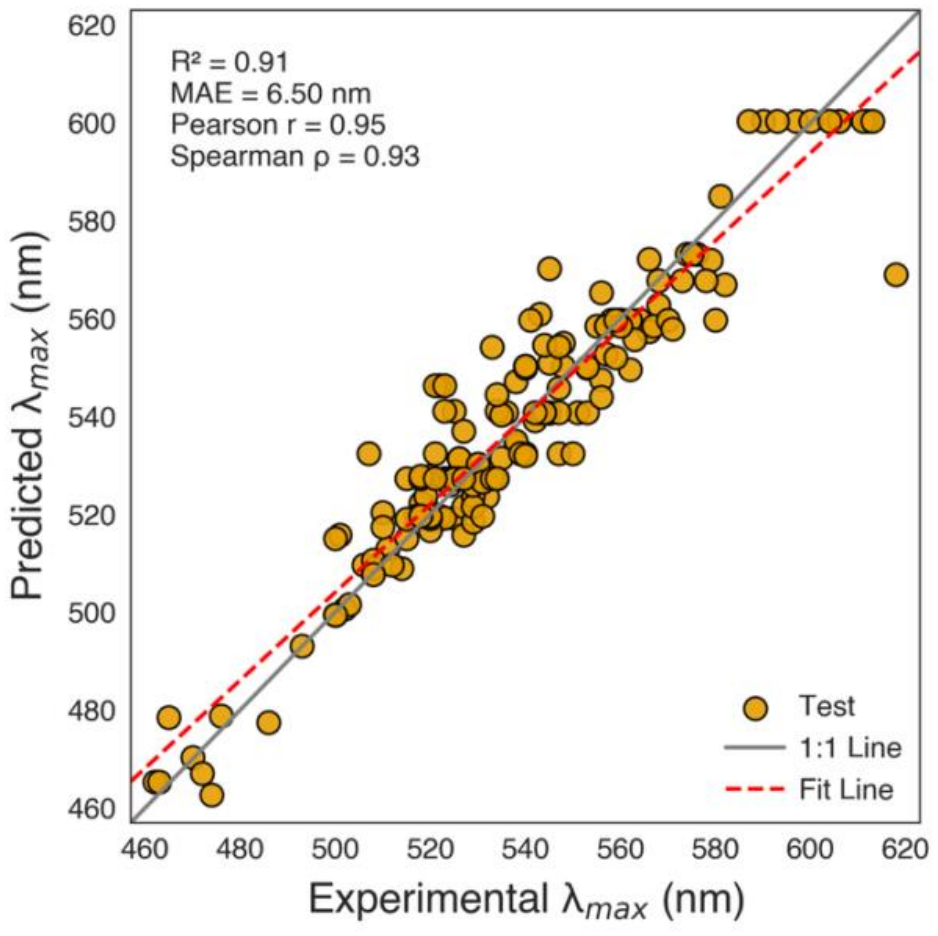
Parity plot comparing experimental absorption maxima (λ_max_) with XGBoost-predicted λ_max_ for the independent test set. Each orange point represents a microbial rhodopsin sequence, and the dashed red line denotes perfect agreement between predicted and experimental values. Performance metrics (R^2^, MAE, Pearson correlation *r*, and Spearman correlation *ρ*) are shown in the inset to quantify model performance on the independent test set.

**Figure 4.**
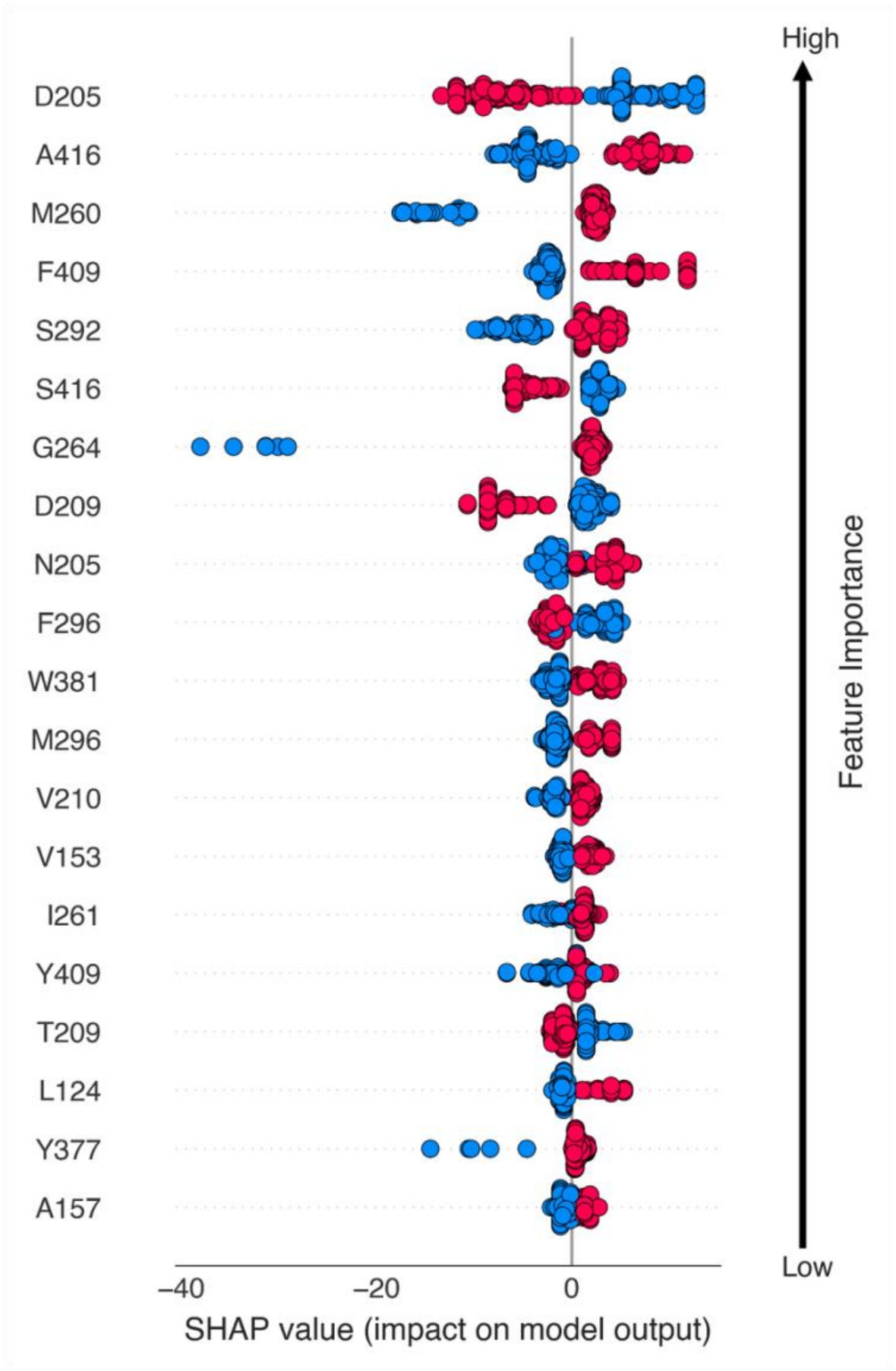
SHAP summary plot for the XGBoost model evaluated on the independent test set. The 20 most important features are ordered vertically by mean absolute SHAP value, with each point representing an individual rhodopsin sequence. Horizontal position indicates the SHAP value, reflecting the magnitude and direction of each feature’s contribution to the predicted λ_max_ relative to the baseline prediction, such that broader spreads correspond to greater influence. Point color denotes the binary feature value (blue, absence of the corresponding residue; red, presence).

Several features emerged as dominant contributors to λ_max_ prediction: D205, A416, M260, F409, and S292. These features exhibit both high SHAP importance and a broad spread of SHAP values in both directions, indicating that they strongly influence the λ_max_ prediction across the dataset. The directionality of the SHAP contributions further revealed their distinct association with predicted spectral shifts. The presence of A416, M260, F409, and S292 was generally associated with positive SHAP values and increased predicted λ_max_ values, consistent with red-shifting behavior. In contrast, D205 predominantly contributed negative SHAP values, indicating a tendency toward blue-shifted predictions.

Not all influential features ranked among the top five contributors. For example, G264 displayed a relatively broad SHAP distribution despite a lower overall ranking, suggesting that it contributes substantially to the λ_max_ prediction for a smaller subset of rhodopsins. We also observed opposing contributions from features corresponding to different amino acid identities at the same sequence position (e.g., A416 versus S416). This behavior highlights the importance of amino acid identity, as substitutions at a single position can have markedly different associations with predicted λ_max_.

To further investigate the role of chromophore-proximal residues, we examined feature importance in the reverse ablation models. Individual feature analysis revealed that features P154, A412, and S415 ranked among the 20 most important features identified by SHAP in their respective XGBoost models (ranks 12, 12, and 16; **Table S5**). Despite their high importance, incorporation of these residues did not improve the cross-validation performance of XGBoost (**Table S4A**). This observation suggests that these additional residues near the chromophore may carry mechanistic information regarding spectral tuning that is already captured by the 24 residues. In contrast, positions 421 and 422 were not ranked among the most influential features (ranks 27 and 36) but produced small, measurable improvements in predictive accuracy, with positions 421 and 422 reducing both cross-validation and test-set MAE for Ridge regression, and position 421 also for Random Forest (**Table S4**). The fourth such combination involved position 412, which ranked highly in the SHAP analysis of XGBoost and improved predictive performance in Random Forest. These findings underscore the distinction between feature importance and predictive utility: highly important features are not necessarily those that improve model performance, whereas lower-ranked features may provide complementary information that improves prediction. Together, these analyses demonstrate that interpretable ML can identify dominant spectral-tuning residues, while the additional pocket residues provide little predictive information beyond the 24-residue set (baseline). Many of the highest-ranked features correspond to residues within or adjacent to the retinal binding pocket, consistent with the established role of the local electrostatic and steric environment in governing rhodopsin spectral tuning.

Beyond residue-level interpretation, we investigated the occurrence of identical predicted λ_max_ values for distinct test-set sequences with experimental λ_max_ between 587 and 613 nm (**Figure 3**) by analyzing the underlying feature space using unsupervised learning. K-means clustering identified five clusters according to the elbow criterion. Projection of the feature space onto two principal components revealed substantial overlap among many sequences with similar predicted λ_max_ values (**Figure S2B**). This overlap indicates that these sequences occupy similar regions in the projected feature space despite sequence-level differences, suggesting that the selected chromophore-proximal residues encode comparable spectral information. Such overlap may limit the model’s ability to distinguish among these sequences and may contribute to the convergence of their predicted λ_max_ values.

### 4. KR2 Case Study: From ML-Prioritized Residues to Structural Hypotheses

To investigate the structural basis of the spectral tuning effects associated with residues identified by SHAP analysis, we selected KR2 as a representative case study. KR2 constitutes one of the most highly represented microbial rhodopsin families in the dataset, accounting for approximately 20% of all sequences (*n=*176; **Figure S3**), and spans a broad λ_max_ range. In addition, its experimentally determined structure and extensive prior experimental and computational characterization make it an attractive system for mechanistic investigation.

To select representative variants for molecular simulation, we first identified KR2 mutants exhibiting pronounced spectral shifts relative to the wild type. We then mapped the highest-ranking SHAP features from the aligned feature space onto the native KR2 sequence. Because the ML model uses residue indices derived from multiple sequence alignment, whereas variant annotations follow family-specific residue numbering, positional mapping was required prior to mutant selection **(Table S1)**. Mapping of the highly influential features G264 and S416 identified two experimentally characterized KR2 variants, G153V and S254M, corresponding to strongly blue-shifted and red-shifted phenotypes, respectively. These variants span the extremes of the experimentally measured λ_max_ values for KR2 (G153V: 465 nm; WT: 525 nm; S254M: 579 nm) and therefore provide a focused case study to investigate whether structural and electronic changes associated with these substitutions are consistent with their observed spectral shifts.

### 5. Molecular Dynamics Reveals Structural Determinants of Spectral Tuning

Mutations within the retinal-binding pocket can alter spectral properties by modifying chromophore geometry, electrostatic interactions, hydration, and steric confinement.^1,4,71,80,81^ The two variants identified through the ML feature importance analysis, G153V and S254M, are located within the retinal-binding pocket **(Figure 2)** and represent residues predicted to influence spectral tuning. To investigate the structural changes associated with these spectral shifts, we compared the MD trajectories of WT KR2 and the two mutant systems. The analyses focused on global protein stability, retinal-binding-pocket remodeling, retinal conformational dynamics, and chromophore–protein interaction networks.

#### 5.1. Global Structural Changes

We first assessed the overall structural stability of the WT, G153V, and S254M systems by analyzing the backbone root-mean-square deviation (RMSD) over three independent 1 μs simulations (**Figure S11**). All three systems remained structurally stable throughout the simulations, exhibiting only modest deviations from their initial conformations. WT KR2 showed the lowest average RMSD of 1.71 ± 0.04 Å, while G153V and S254M mutants displayed slightly higher but comparable average deviations of 1.89 ± 0.10 Å and 1.88 ± 0.09 Å, respectively (mean ± SD; *n=*3 independent replicates). These results indicate that neither mutation substantially perturbs the global fold of KR2.

Root-mean-square fluctuation (RMSF) analysis of Cα atoms further revealed that high flexibility was primarily confined to the N- and C-terminal residues in all three systems (**Figure S12**). Outside these terminal regions, the loops connecting transmembrane helices showed moderately elevated fluctuations, generally remaining below 2 Å across all three systems.

Collectively, these results indicate that the G153V and S254M mutations do not substantially affect the overall structural integrity of KR2. This suggests that the observed spectral shifts are more likely associated with localized changes within the retinal-binding pocket than with large-scale conformational rearrangements of the protein.

#### 5.2. Local Pocket Remodeling

We then examined localized structural changes around the chromophore by assessing residue-level flexibility and the geometry of the retinal-binding pocket. RMSF analysis showed localized differences in flexibility near the mutation sites G153 (H4) and S254 (H7) compared with WT (**Figure S12**). Helix-specific RMSD analysis further revealed conformational changes in the transmembrane helices, consistent with the observed flexibility differences (**Figure S13**). In the G153V mutant, helix H4 displayed the largest deviation (average RMSD: 0.60 Å), whereas helices H6 and H7 showed smaller deviations. In contrast, the S254M mutant showed higher deviations in H6 and H7, with average RMSD values of 0.67 Å and 0.64 Å, respectively, corresponding to increases of approximately 0.15 Å relative to WT.

To quantify the consequences of these local rearrangements, we analyzed the volume of the retinal binding pocket (**Figure 5A**). Among the three systems, S254M exhibited the largest pocket volume, with an average volume of 665.30 ± 37.62 Å^3^ (mean replicate median: 656.78 Å^3^), followed by G153V (average: 570.15 ± 105.29 Å^3^; mean replicate median: 562.68 Å^3^) and WT (average: 528.01 ± 52.28 Å^3^; mean replicate median: 506.66 Å^3^). S254M showed consistently larger pocket volumes across the three replicates, whereas G153V displayed substantial replicate-to-replicate variability.

**Figure 5.**
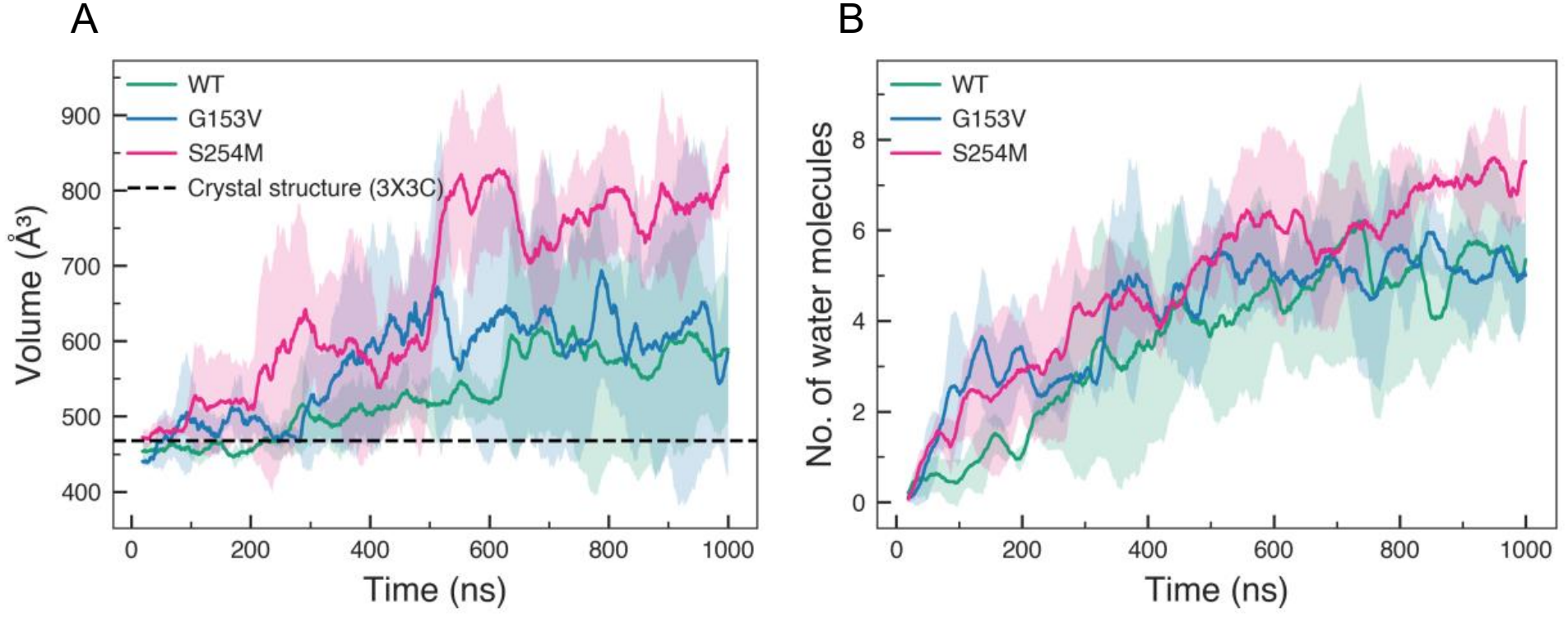
Mutation-induced changes in the retinal-binding pocket volume and hydration. Traces are colored by system (teal green, WT; blue, G153V; magenta, S254M) in both panels. **(A)** Time evolution of the retinal-binding pocket volume. S254M shows the greatest pocket expansion over the course of the simulation, whereas WT maintains the most compact pocket. **(B)** Time evolution of the number of water molecules within the retinal-binding pocket, showing enhanced hydration in S254M relative to WT and G153V. Solid lines represent the pointwise mean of the 20-frame running-average profiles across three independent replicates, and shaded regions indicate ±1 SD across replicates. The dashed horizontal line in panel A indicates the retinal-binding pocket volume calculated from the crystal structure (PDB ID: 3X3C).

To further quantify the pocket rearrangement, we measured the center-of-mass (COM) distance between helices H2 and H7, which form opposing walls of the retinal-binding pocket (**Figure S14**). The S254M mutant showed an increase in inter-helix separation, with an average COM distance of 13.02 Å, compared with approximately 12.76 Å for both WT and G153V. This increase is consistent with the observed expansion of the retinal-binding pocket and suggests greater separation between H2 and H7 in S254M. The larger pocket was accompanied by increased hydration, with S254M containing the highest average number of pocket water molecules (4.85 ± 0.14), followed by G153V (4.17 ± 0.70) and WT (3.61 ± 1.09) (**Figure 5B**). Between-replicate variability in hydration was greater for WT and G153V than for S254M.

Together, these analyses reveal distinct pocket-remodeling effects associated with the two mutations. G153V was associated with localized rearrangements in H4 and substantial variability in pocket volume, whereas S254M showed more pronounced pocket expansion, increased hydration, and altered local pocket geometry. These differences in the local environment may influence retinal conformation and chromophore–protein interactions, providing a potential structural basis for the experimentally observed blue- and red-shifted absorption maxima.

#### 5.3. Retinal Conformational Change

To evaluate the effects of the mutations on retinal stability and conformation, we analyzed the RMSD of retinal (LYR) heavy atoms using two alignment approaches: (i) alignment on the retinal heavy atoms to quantify internal conformational changes relative to the initial minimized retinal geometry and (ii) alignment on the protein backbone to assess retinal displacement within the binding pocket.

Relative to the initial retinal geometry, the G153V mutant exhibited the largest conformational deviation, with an average RMSD of 1.20 ± 0.30 Å, compared with 0.78 ± 0.09 Å and 0.84 ± 0.02 Å for WT and S254M, respectively (**Figure 6A**). This increased chromophore deviation is associated with steric effects from the V153 isopropyl side chain. A similar trend was observed when retinal motion was measured relative to the protein backbone (**Figure 6B**). G153V displayed the largest displacement within the binding pocket, with an average RMSD of 1.66 ± 0.24 Å, whereas WT (1.04 ± 0.09 Å) and S254M (1.22 ± 0.14 Å) showed considerably smaller deviations. Together, these results suggest that G153V is associated with both internal deformation and displacement of the retinal chromophore, whereas S254M maintains a comparatively stable retinal geometry despite the increased pocket volume observed in Section 5.2.

**Figure 6.**
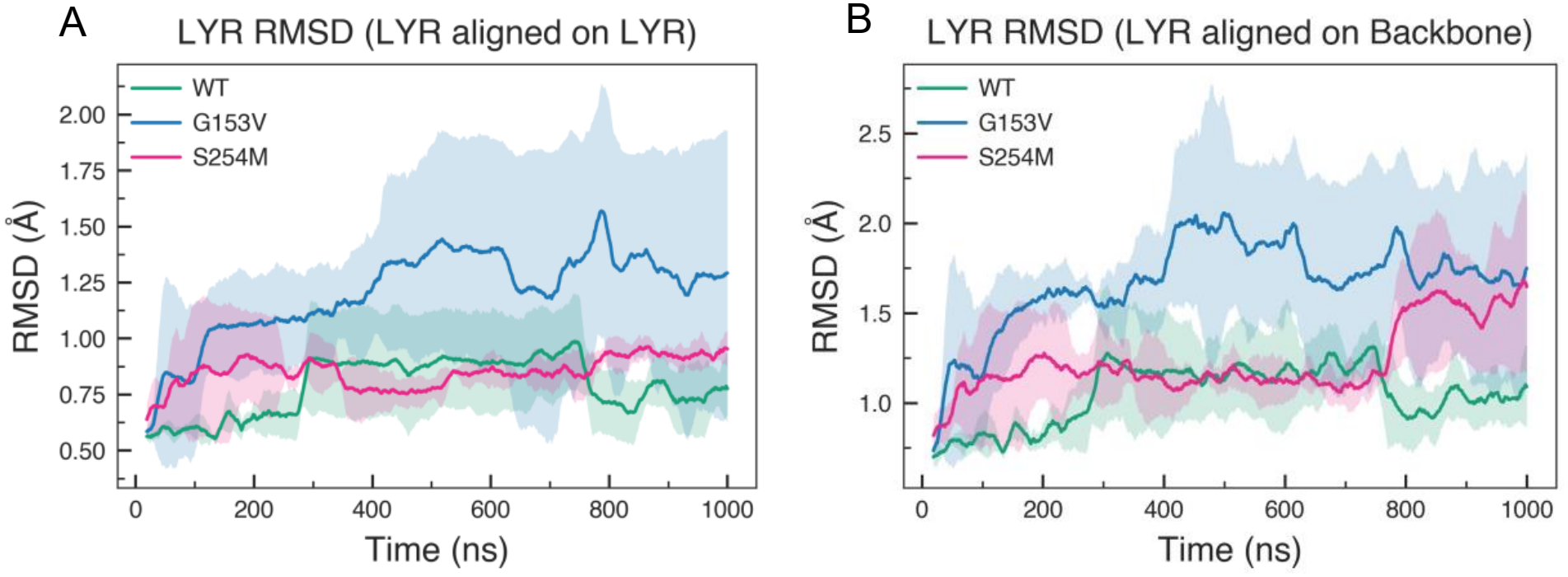
Root mean square deviation (RMSD) analysis of the retinal chromophore. **(A)** LYR heavy-atom RMSD calculated relative to the initial minimized retinal geometry, reflecting the internal conformational stability of the chromophore. **(B)** LYR heavy-atom RMSD calculated after aligning on the protein backbone, relative to the same reference, reflecting displacement of the chromophore within the binding pocket. Colors, lines, and shading as in Figure 5.

To further characterize retinal displacement, we measured the distance between the center of mass (COM) of the β-ionone ring and the Cα atom of residue 153 (**Figure 7**). The G153V mutant exhibited a substantially larger separation (6.97 Å) than WT (5.37 Å), whereas S254M remained nearly identical to WT (5.30 Å). This difference indicates a change in the position of retinal relative to residue 153, consistent with mutation-associated chromophore repositioning within the binding pocket.

**Figure 7.**
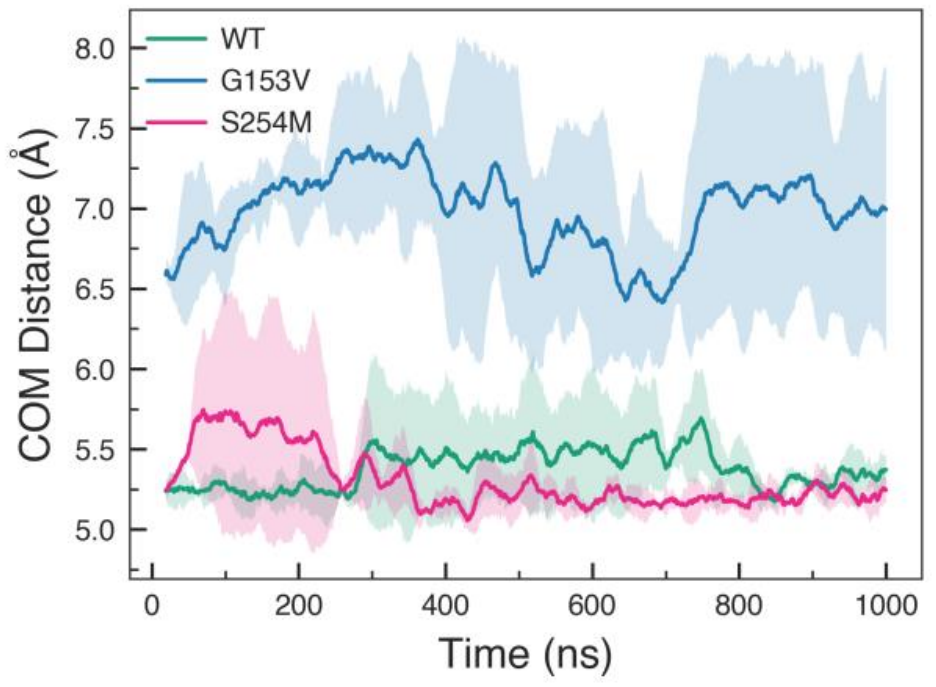
Distance between the center of mass (COM) of the β-ionone ring of retinal and the Cα atom of residue 153 in helix 4. The distance tracks the changes in retinal positioning relative to the G153 mutation site throughout the simulations of WT, G153V, and S254M. Colors, lines, and shading as in Figure 5.

Consistent with these findings, atomic-level RMSF analysis of retinal revealed elevated fluctuations in G153V, particularly within the β-ionone ring, the C19 methyl substituent, and several atoms along the polyene chain (**Figure S15**). In contrast, WT and S254M displayed comparatively uniform and lower-amplitude fluctuations. The increased mobility observed in G153V supports the presence of greater internal conformational variability in the chromophore.

To identify the structural origins of these changes, we examined the retinal dihedral angles (**Figure S16**). The most pronounced differences were observed for torsion 12 (C7–C8–C9–C19), defined around the C8–C9 single bond at the β-ionone end of the polyene chain. G153V exhibited a broad, bimodal distribution, with peaks at −95° and +100° and relative populations of 62 ± 26 % and 38 ± 26 %, respectively (mean ± SD, *n*=3). In contrast, WT predominantly sampled conformations around +115° (74 ± 25 %), whereas S254M exhibited two more concentrated populations around −120° and +120° (49 ± 30 % and 51 ± 30 %, respectively). These torsional distributions indicate broader conformational sampling around the C8–C9 bond in G153V compared with WT and S254M (**Figure 8**).

**Figure 8.**
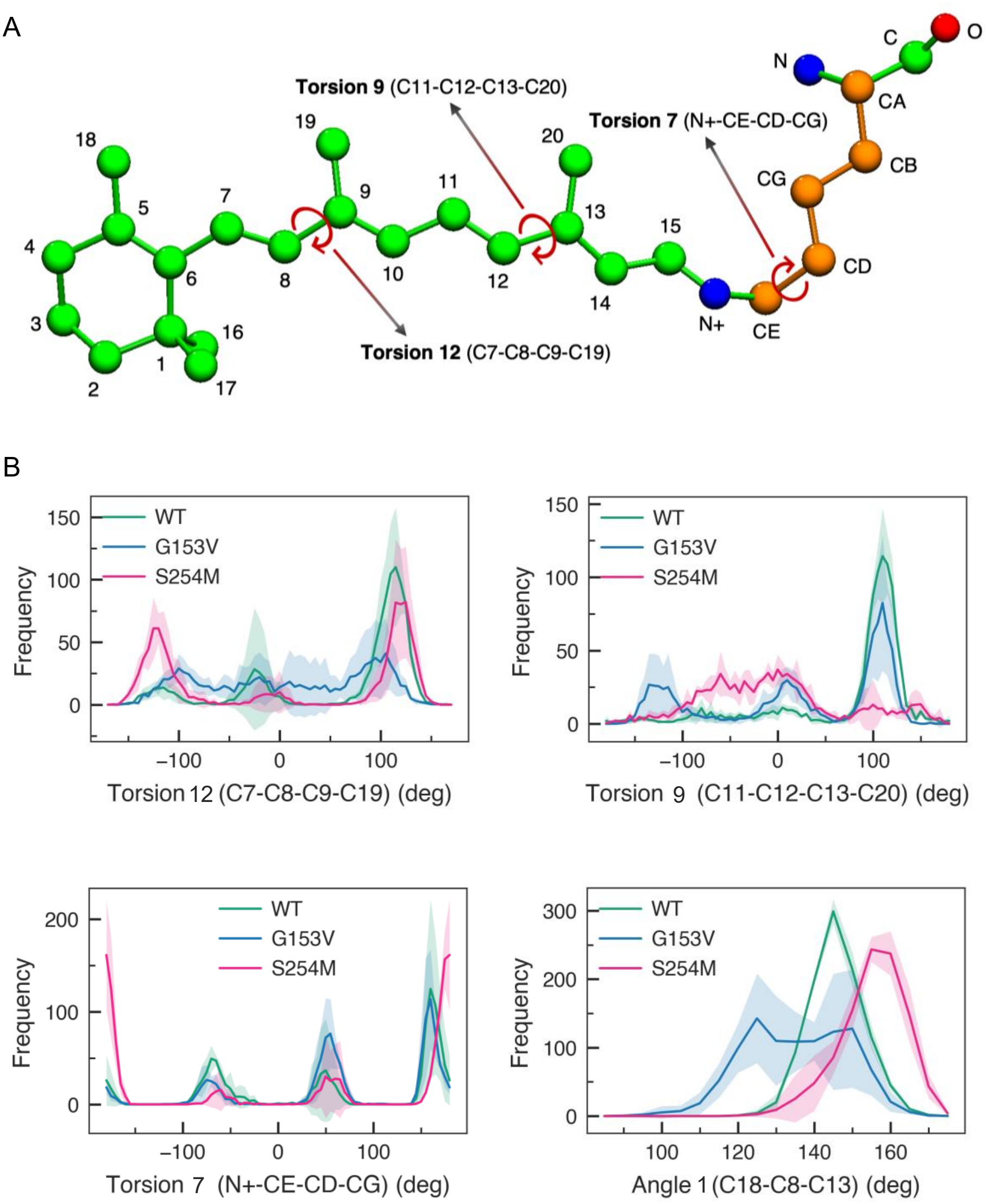
Torsional and geometric descriptors of retinal conformation. **(A)** Structure of all-*trans*-retinal covalently linked to the conserved lysine via a protonated Schiff base (PSB), with atom indices indicated. Torsional angles along the polyene chain and the lysine linker are highlighted. **(B)** Frequency distributions of three torsional angles and one geometric angle for WT, G153V, and S254M. The torsional distributions report local twisting along the polyene chain and at the Schiff-base linkage, and the geometric angle reports global bending across the β-ionone ring and polyene chain. Colors as in Figure 5.

A similar trend was observed for torsion 9 (C11–C12–C13–C20), spanning the central region of the polyene chain. WT displayed a relatively narrow distribution, whereas G153V sampled a broader range of conformations with substantial variability between replicates. In contrast, S254M exhibited a distinct distribution shifted toward negative torsional angles. Analysis of torsion 7 (N⁺– CE–CD–CG), which describes the conformation of the retinal-linked lysine side chain near the protonated Schiff-base, revealed that WT and S254M retained stable, near-planar conformations. In contrast, G153V displayed a broadened and strongly shifted distribution, suggesting increased torsional variability in the retinal–linked lysine associated with local steric effects near the mutation site (**Figure 8**).

To further characterize the overall shape of the retinal chromophore, we analyzed geometric angle 1 (C18–C8–C13), which describes the relative orientation of the β-ionone ring and polyene chain. G153V exhibited the smallest average angle (135.30°), indicative of a more bent chromophore conformation. In contrast, S254M showed the largest average angle (155.21°), consistent with a more extended retinal geometry, while WT displayed intermediate behavior (145.82°) (**Figure 8**). These observations were further supported by retinal radius-of-gyration analysis, which showed nearly identical average Rg values for WT and G153V (6.76 Å), indicating comparable chromophore compactness. In contrast, S254M exhibited a larger Rg (6.88 Å), consistent with more extended chromophore geometry (**Figure S17**).

Collectively, the RMSD, RMSF, torsional, and geometric analyses indicate that G153V is associated with substantial retinal bending, displacement, and increased conformational variability, consistent with a less planar chromophore geometry. In contrast, S254M maintains a comparatively extended retinal geometry despite the expansion of the binding pocket. These differences may influence chromophore conjugation and charge delocalization, providing a structural basis for the experimentally observed blue- and red-shifted absorption maxima of G153V and S254M, respectively. The subsequent QM/MM geometry optimization and BLA analyses examine whether these structural differences are accompanied by changes in the electronic properties of retinal.

#### 5.4. Retinal Chromophore-Protein Interaction Network

To investigate how the mutations alter the local environment of the retinal chromophore, we characterized hydrogen-bonding interactions, protonated Schiff base (PSB) stabilization, and hydrophobic contacts within the retinal-binding pocket.

Analysis of the hydrogen-bond network revealed that both mutants formed more hydrogen bonds on average than WT (**Figure 9**). The average number increased from 1.05 in WT to 1.19 in G153V and 1.45 in S254M. However, the interaction patterns differed between the two mutants. In G153V, the PSB maintained interactions with both counterions, Asp116 and Asp251, with hydrogen-bond occupancies of 35.20 ± 17.29% and 46.44 ± 24.67%, respectively. In contrast, the expanded and more hydrated pocket of S254M strongly favored PSB–Asp251 over PSB–Asp116, with occupancies of 86.36 ± 8.79% and 3.79 ± 5.62%, respectively, while supporting a broader water-mediated hydrogen-bond network.

**Figure 9.**
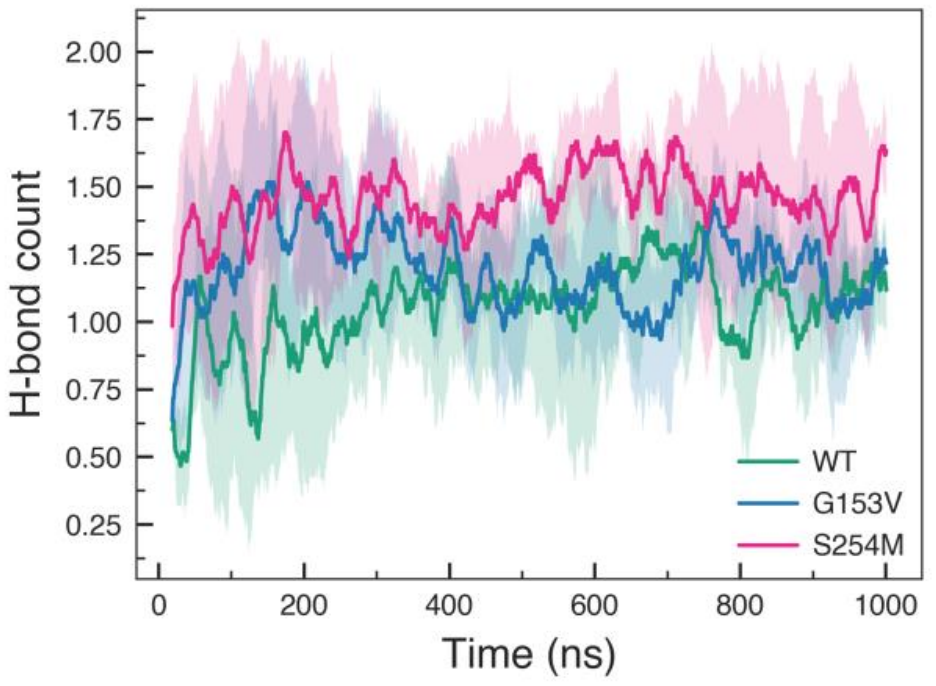
Hydrogen bonding at the retinal protonated Schiff base (PSB). Time evolution of the number of hydrogen bonds formed between the PSB and nearby counterion residues and water molecules, compared across WT, G153V, and S254M. Colors, lines, and shading as in Figure 5.

To further examine PSB stabilization, we monitored distances between the Schiff-base nitrogen (N⁺) and the carboxylate carbon (CG) of the primary and secondary counterions, Asp116 and Asp251, respectively (**Figure 10**). In WT, the PSB interacted more closely with Asp116, maintaining a median N⁺–CG distance of 3.91 Å, consistent with a salt-bridge interaction. The interaction with Asp251 was weaker, with a median separation of 4.36 Å.

**Figure 10.**
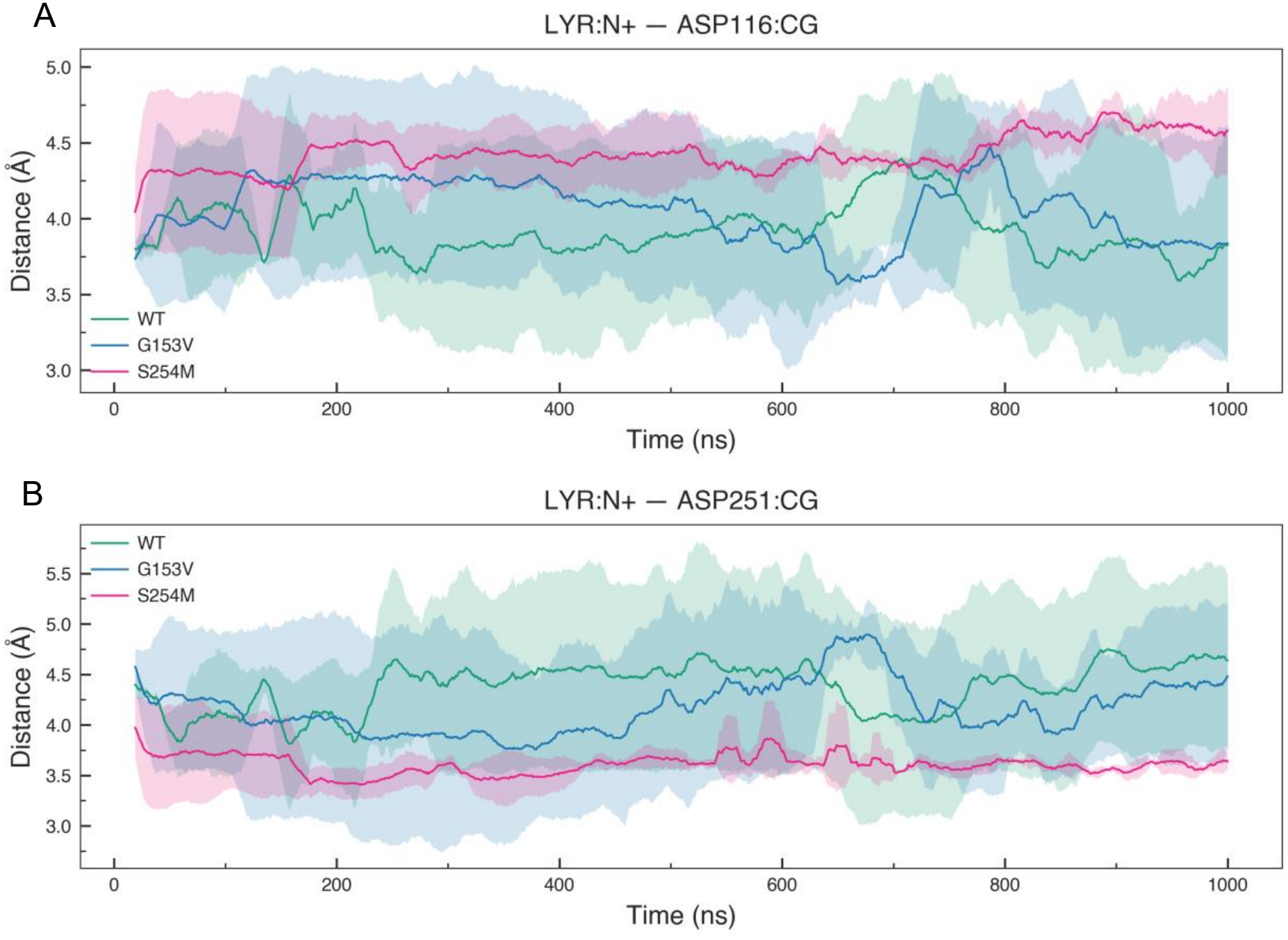
Distance between the retinal protonated Schiff base nitrogen (N+) and the central carboxylate carbon (CG) of the counterion residues Asp116 and Asp251 in WT, G153V, and S254M KR2. **(A)** N^+^–CG distance to Asp116. **(B)** N^+^–CG distance to Asp251. Colors, lines, and shading as in Figure 5.

The S254M mutant exhibited a markedly different interaction pattern. The PSB preferentially interacted with Asp251, maintaining a median distance of 3.58 Å, while the interaction with Asp116 became weaker (median distance: 4.44 Å). This rearrangement was accompanied by increased hydration within the retinal-binding pocket, suggesting that water molecules may contribute to PSB stabilization through a more distributed interaction network.

In contrast, G153V displayed an interaction geometry in which the PSB remained in close proximity to both counterions. Median distances of 3.96 Å and 4.22 Å to Asp116 and Asp251, respectively, are consistent with potential stabilization through interactions with both counterions. This interaction pattern indicates a more closely coordinated PSB counterion network than in WT or S254M.

To assess hydrophobic interactions around the chromophore, we calculated the contact occupancy of residues located within 3.5 Å of the β-ionone ring throughout the simulation (**Figure S18**). The G153V mutant exhibited frequent hydrophobic contacts involving Phe178 (30.57%), Trp215 (24.94%), Val153 (14.12%), Tyr222 (12.25%), Trp113 (10.36%), and Tyr218 (5.99%), indicating tight packing around the chromophore. WT displayed a different contact pattern, with occupancies of Phe178 (21.94%), Tyr222 (13.12%), Trp113 (5.66%), Tyr218 (5.63%), and Tyr 110 (3.16%). In contrast, S254M retained prominent hydrophobic interactions with Phe178 (54.21%) and Tyr222 (22.04%), while most other hydrophobic contacts were substantially diminished. The increased hydration observed in S254M, together with its expanded pocket, is consistent with a more solvent-accessible chromophore environment despite the persistence of these two prominent hydrophobic contacts.

Taken together, these analyses reveal distinct interaction networks in the two mutant systems. G153V maintains interactions with both PSB counterions and shows frequent hydrophobic contacts around the β-ionone ring, whereas S254M favors interaction with Asp251 and exhibits increased pocket hydration. These differences are consistent with the distinct retinal conformations observed in Section 5.3 and provide a structural basis for investigating the experimentally observed blue-shifted and red-shifted absorption maxima of G153V and S254M, respectively.

### 6. QM/MM Geometry Optimization and Bond-Length Alternation Analysis

To further examine the effects of the structural changes identified by MD simulations on the retinal chromophore, we performed QM/MM geometry optimization followed by bond-length alternation (BLA) analysis. BLA characterizes the degree of bond-length alternation along the conjugated polyene chain and serves as a structural indicator of π-electron delocalization in retinal, with smaller values associated with enhanced conjugation and larger values with greater electron localization.

Analysis of the QM/MM-optimized structures revealed distinct BLA patterns for WT and the two mutant systems (**Figure 11; Tables S6-S8**). The WT chromophore exhibited a mean BLA of 0.082 ± 0.011 Å (*n*=4). In contrast, G153V displayed a larger mean BLA (0.102 ± 0.008 Å, *n*=10), indicating greater differentiation between single and double bonds along the retinal polyene chain and consistent with reduced π-electron delocalization. Conversely, S254M exhibited a mean BLA of 0.080 ± 0.006 Å (*n*=5), which was slightly lower than but comparable to WT. Welch’s *t*-test revealed a significant difference between G153V and WT (*t* = 3.17, *p* = 0.031), whereas no significant difference was observed between S254M and WT (*t* = −0.41, *p* = 0.702). However, the BLA of one WT structure (Rep3.1, 0.098 Å) was within the range observed for G153V.

**Figure 11.**
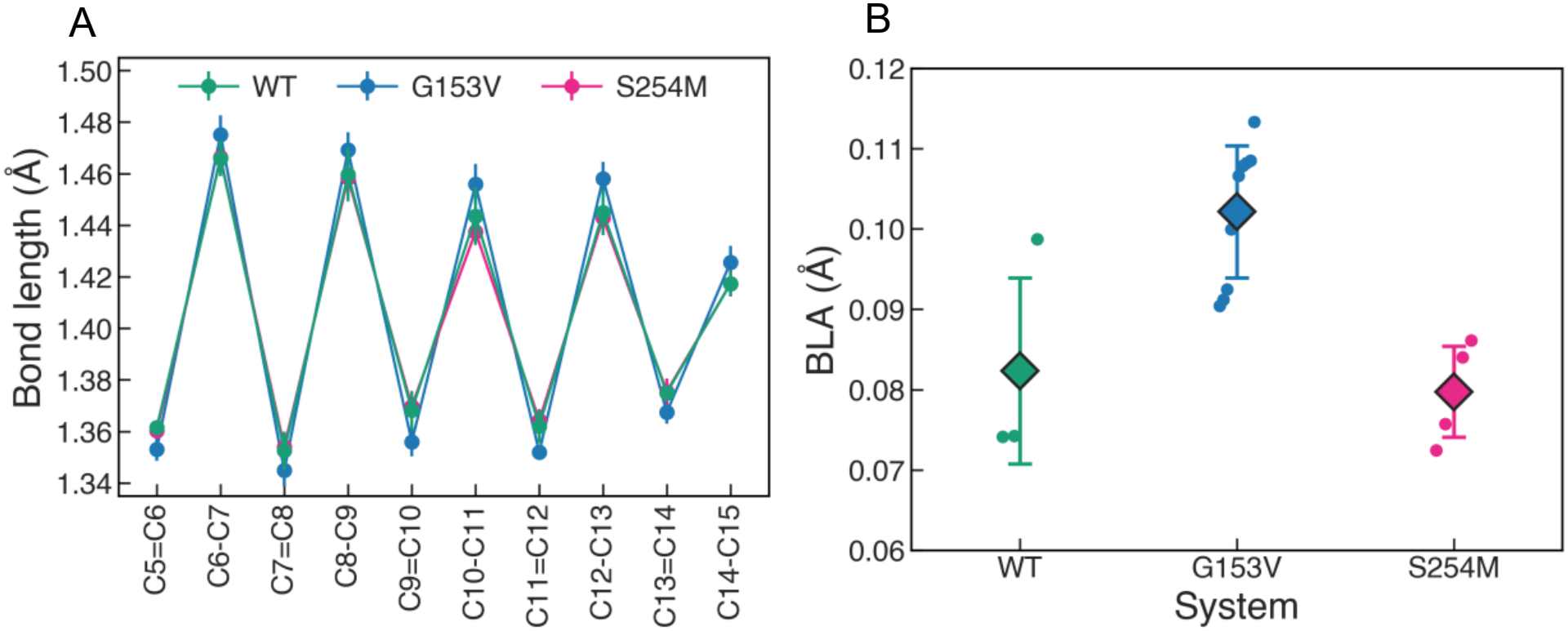
Bond-length alternation (BLA) analysis of the retinal polyene chain following QM/MM geometry optimization. **(A)** Individual C–C single and C=C double bond lengths along the polyene chain for WT, G153V, and S254M, where alternating maxima and minima correspond to single and double bonds, respectively. **(B)** BLA values for individual representative QM/MM-optimized structures (small points), with diamonds indicating the mean and error bars representing ±1 SD across structures. BLA was calculated as the difference between the average C–C and C=C bond lengths, excluding the C15=N⁺ Schiff-base bond. Geometries were optimized at the B3LYP/6-31G* level. Colors as in Figure 5.

We also evaluated BLA near the protonated Schiff base (BLA_PSB_), calculated as the difference between the C14–C15 and C15=N⁺ bond lengths. The mean BLA_PSB_ was 0.111 ± 0.007 Å for WT, 0.125 ± 0.009 Å for G153V, and 0.108 ± 0.005 Å for S254M, consistent with the overall polyene BLA analysis. The difference between G153V and WT was statistically significant (*t* = 3.44, *p* = 0.010), whereas no significant difference was observed between S254M and WT (*t* = −0.59, *p* = 0.577).

Collectively, the QM/MM geometry optimization and BLA analyses revealed opposing effects of the two mutations on retinal geometry. The blue-shifted G153V mutant exhibited increased bond-length alternation, consistent with reduced π-electron delocalization, whereas the red-shifted S254M showed a modest decrease in BLA, suggesting slightly enhanced conjugation relative to WT. Together with the MD-derived conformational differences, these findings support a molecular interpretation in which mutation-induced changes in retinal geometry and conjugation contribute to the experimentally observed blue-shifted and red-shifted absorption maxima of G153V and S254M, respectively.

## DISCUSSION

Here, we couple interpretable machine learning, which prioritizes candidate spectral-tuning residues across hundreds of sequences, with atomistic molecular dynamics (MD) simulations and quantum mechanics/molecular mechanics (QM/MM) calculations using KR2 as a representative system to investigate the molecular basis of spectral tuning.

Two approaches have been used to study spectral tuning in microbial rhodopsins. Physics-based modeling (MD and QM/MM) provides atomic- and electronic-level insights into the determinants of λ_max_ but is computationally costly and difficult to scale across sequence space. Statistical or machine learning models scale readily but offer limited mechanistic insight, predicting λ_max_ without explaining how specific sequence variations alter absorption. Prior data-driven predictions of microbial rhodopsin λ_max_ have used both sequence-based and structure-based approaches. The sequence-based statistical model of Karasuyama *et al.* reported a λ_max_ prediction error of approximately 7.8 nm, while Inoue *et al*. subsequently used machine learning to guide experimental discovery of red-shifted rhodopsins.^14,18^ Structure-based deep learning (RhoMax) achieved comparable accuracy of approximately 6.8 nm by encoding binding pocket geometry.^21^ These approaches advanced predictive accuracy, but establishing how prioritized residues alter retinal structure and electronic properties remains an important challenge.

Among the 13 regressors, XGBoost achieved the best performance, predicting λ_max_ to a test-set R^2^ of 0.91 and an MAE of 6.5 nm using one-hot–encoded chromophore-proximal residues alone (**Figure 3**). Gradient boosting captures nonlinear relationships among residue features, while SHAP analysis provides a means of interpreting their contributions to model predictions. The lower performance of the linear Ridge model (R^2^ = 0.86; MAE = 8.96 nm) compared with the tree-based ensembles **(Figure S9)** suggests that nonlinear relationships contribute to predictive performance. These findings also suggest that relationships among residue features may not be strictly additive, highlighting potential limitations of previously used additive approaches in capturing inter-residue effects.^14^ A one-hot representation of chromophore-proximal residues achieved competitive λ_max_ predictive performance for the present task, without requiring additional physicochemical descriptors or protein language model embeddings. Adding any of nine further residues within 5 Å of the chromophore did not consistently improve performance **(Table S4, Figure S10),** indicating that the 24 selected positions (baseline) capture much of the predictive information available from the tested positions. However, accuracy comparisons across published predictors remain approximate because datasets, train/test splits, and target composition differ between studies. The present results therefore demonstrate competitive performance on this dataset and split, rather than general methodological superiority across rhodopsin prediction tasks.

The model also showed a limitation in distinguishing among some sequences. Predictions converged for a subset of 56 sequences with experimental λ_max_ values ranging from 569 to 615 nm across training and test sets, all of which received an identical prediction of 600.3 nm, producing a characteristic horizontal trend in the parity plot. Feature analysis revealed that these sequences shared identical encodings at the 24 selected positions and therefore occupied the same coordinate in the PCA projection, despite differences in their full sequences **(Figure S2B).** This overlap reflects identical encodings of the selected chromophore-proximal residues captured by the model, although λ_max_ is influenced by the local environment surrounding the retinal chromophore. This also highlights limitations of the selected feature representation, which does not capture all sequence and structural differences that could affect spectral tuning. This limitation may be compounded by the scarcity of strongly red-shifted variants in the dataset, where most λ_max_ values cluster between 500 and 550 nm, making the far-red region a valuable target for future data collection. Experimental uncertainty in the reported λ_max_ values arising from heterogeneous measurement conditions may further contribute to the observed variation in experimental λ_max_ values.

SHAP analysis of the XGBoost model identified a compact set of dominant determinants, including D205, A416, M260, F409, and S292, together with G264 and S416 **(Figure 4).** The magnitude and direction of several of these contributions are consistent with established color-tuning behavior. The association of D205 with lower predicted λ_max_ is consistent with the established blue-shifting electrostatic influence of the negatively charged D85 counterion in BR.^81^ The red shift produced by neutralizing this counterion (D85N) further supports the role of counterion charge in spectral tuning.^82^ The red-shifting effect associated with A416 is consistent with mutagenesis at the homologous position in *pharaonis* phoborhodopsin (T204A)^83^ and in HwBR (A223T)^84^, where the corresponding substitutions produce red- and blue-shifts, respectively. The predicted effects of alternative amino acids at this alignment position are also consistent with experimental color tuning behavior reported in BR and KR2.^14,81^ Agreement with independent site-directed mutagenesis studies indicates that the model captures physical determinants of spectral tuning rather than dataset-specific correlations.

SHAP provides a statistical attribution of model behavior rather than a direct mechanistic explanation, making structural and electronic validation necessary. The chromophore-proximal residues used as features are spatially and evolutionarily correlated, so SHAP importance may be distributed among related positions rather than isolate a single causal site. Consistent with this, reverse ablation analysis showed that feature importance and predictive utility do not necessarily coincide. For example, P154, A412 and S415 ranked among the 20 most important features but did not reduce both cross-validation and test-set MAE when added individually, whereas G421 and I422 improved the performance of other models despite their lower SHAP ranks **(Tables S4 and S5)**. This distinction between feature attribution and predictive contribution is important when interpreting ML models for protein-function prediction.

The KR2 case study examined two ML-selected variants spanning a broad spectral range: the blue-shifted G153V (465 nm) and the red-shifted S254M (579 nm). Both mutations preserved the overall fold, with mean backbone RMSD values of 1.88–1.89 Å relative to their initial structures, compared with 1.71 Å for WT. However, they showed distinct local structural changes. G153V exhibited substantial retinal deformation, including an increased distance between the β-ionone ring COM and the Cα atom of residue 153 (6.97 Å versus 5.37 Å in WT) and a more bent chromophore geometry (C18–C8–C13 angle: 135.3° versus 145.8° in WT). Its mean pocket volume (≈570 Å^3^) was slightly larger than that of WT (≈528 Å^3^) but showed substantial replicate-to-replicate variability. S254M, in contrast, showed a more pronounced pocket expansion (≈665 Å^3^), increased hydration (4.85 versus 3.61 pocket water molecules in WT), and a more extended retinal geometry (C18–C8–C13 angle: 155.2°). The counterion network also differed among the systems: WT primarily favored interaction with Asp116, G153V maintained close proximity to both Asp116 and Asp251, and S254M preferentially interacted with Asp251 within a more hydrated environment. These interaction patterns are qualitatively consistent with the compact and expanded Schiff-base cavity conformations documented crystallographically for pentameric KR2, in which pocket architecture influences the proximity of Asp116 to the protonated Schiff base.^85^ Previous structural studies also reported absorption maxima of approximately 566 and 528–530 nm for monomeric and pentameric KR2 crystals, respectively, under different structural and experimental conditions.^85^ Together, these comparisons suggest that mutation-associated changes in pocket geometry, hydration, and counterion interactions may contribute to the distinct spectral shifts observed in G153V and S254M.

These findings also provide additional insight into an anomaly reported by Karasuyama *et al.,* who identified KR2 Gly153 variants as major sources of prediction error, with experimentally observed blue shifts exceeding those predicted by their model by more than 25 nm.^14^ They noted that a bulky substitution at Gly153 could rotate the β-ionone ring and shorten the effective π-conjugated system. Our simulations provide further atomistic evidence consistent with this interpretation: the G153V substitution was associated with an increased distance between the β-ionone ring COM and the Cα atom by ∼1.6 Å relative to WT, along with greater retinal deformation and altered torsional distributions.

Together, these observations point to a common mechanism: λ_max_ is influenced by both retinal planarity, which affects π-conjugation, and the electrostatic environment of the protonated Schiff base. In G153V, steric distortion shortens the effective conjugation, while close interactions with both counterions and the surrounding hydrogen-bond network localizes the Schiff-base positive charge, contributing to a hypsochromic (blue) shift. In S254M, enhanced retinal planarity extending conjugation, increased hydration, and a shift in the dominant counterion interaction toward Asp251 may alter the PSB environment and contribute to a bathochromic (red) shift. Spectral tuning therefore reflects the combined effects of steric constraints, hydration, and electrostatics rather than a single residue acting alone. Although this coupling may be broadly relevant, the specific counterion interactions and the hydration patterns reflect the electrostatic architecture of KR2 and should be tested in other families rather than assumed to transfer.

QM/MM geometry optimization followed by BLA analysis provided further insight into mutation-induced changes in the retinal chromophore. Bond-length alternation, a structural indicator associated with π-electron delocalization, showed a higher mean value in G153V than in WT, whereas S254M exhibited a slightly lower value than WT. The increased mean BLA in G153V is consistent with greater bond-length differentiation and reduced π-electron delocalization along the retinal polyene chain, complementing the steric distortion and reduced retinal planarity observed in the MD simulations. In contrast, S254M showed a modest decrease in BLA, consistent with slightly enhanced conjugation, although its value remained comparable to WT. Together, these results show that the distinct structural environments associated with G153V and S254M are accompanied by corresponding differences in the retinal conjugation. These findings support a molecular interpretation of the experimentally observed blue- and red-shifted λ_max_ values, respectively, although BLA alone does not fully establish the origin of the spectral shifts.

The mutation-specific H-bond reorganization and interactions between the protonated Schiff-base and both counterions in G153V versus a preference for Asp251 and increased hydration in S254M indicate that spectral tuning is associated with the collective Schiff-base interaction network rather than any single contact. This is consistent with reports that hydrogen-bond networks contribute to functional specificity in microbial pump rhodopsins, whereas hydrophobic interaction networks are comparatively conserved.^86^ Because the Schiff-base and counterion network also participates in proton-transfer steps associated with sodium pumping in KR2, the interactions involved in spectral tuning may lie at the interface of color tuning and transport. This complementarity also motivates physics-based validation: RhoMax reported lower predictive accuracy on the test set when retinal coordinates were transferred from the closest structural homologue, which the authors attributed in part to inaccuracies in retinal placement and the absence of conformational relaxation.^21^ This limitation is consistent with the β-ionone-ring conformational variability observed in our MD simulations. In our workflow, interpretable ML identified candidate residues, MD characterized their structural consequences, and QM/MM geometry optimization and BLA analysis further characterized the associated changes in retinal conjugation.

Several limitations remain. The training set is relatively small and imbalanced, with few data points at the spectral extremes, and one-hot representation omits long-range sequence relationships, explicit physicochemical descriptors, conformational descriptors, and evolutionary information. In addition, because the train/test split was stratified by λ_max_ rather than by family, related variants may appear in both sets; KR2 alone accounts for approximately 20% of the sequences. The reported accuracy should therefore be interpreted as performance within the sampled sequence space rather than evidence of transferability to unseen rhodopsin families. Leave-one-family-out evaluation would provide a more stringent test of broader transferability. Mechanistic investigation was limited to two single-point mutants from one family (KR2), leaving higher-order epistasis and potential family-specific effects untested. QM/MM geometry optimization and BLA analysis were performed on representative central structures selected from the identified MD clusters rather than on all trajectory frames. Although the predicted mechanisms are internally consistent across the SHAP, MD, and QM/MM analyses, direct experimental validation of the proposed structural and electrostatic mechanisms through spectroscopic characterization would provide the most stringent test.

The workflow does not depend on a specific machine-learning architecture or protein family and could potentially be adapted to other retinal-binding proteins and to sequence–function problems that require mechanistic interpretation. It also provides a basis for a potential active-learning loop, in which machine learning prioritizes variants, simulation evaluates their mechanistic plausibility, and experimental measurements progressively expand the training data. Such an approach could help address the current scarcity of strongly red-shifted variants. The central contribution of this work is methodological: a workflow that connects statistical residue prioritization with molecular-level investigation to generate mechanistic hypotheses that can be evaluated through simulation and subsequently validated experimentally.

## CONCLUSIONS

We have developed an interpretable, multiscale framework that predicts the absorption maximum (λ_max_) of microbial rhodopsins from sequence-derived features and provides insights into the molecular basis of those predictions. The framework uses classical machine-learning algorithms and a simple one-hot encoding of chromophore-proximal residues, achieving strong predictive performance (XGBoost; R^2^ = 0.91; MAE = 6.5 nm) without complex feature engineering, structural input, or deep-network training. Its integrated SHAP module identifies the residues associated with spectral tuning and reveals the direction of their contributions to predicted λ_max_ values. Subsequent atomistic MD simulations and QM/MM calculations provided molecular-level insights into the effects of ML-prioritized G153V and S254M mutations on retinal-binding pocket geometry, retinal conformation, and the Schiff-base electrostatic network, helping to explain their experimentally observed blue- and red-shifted absorption maxima. These structural and electronic signatures were clearer for the blue-shifted G153V variant than for S254M, whose bond-length alternation remained close to that of the wild type.

By coupling interpretable prediction with physics-based molecular analysis, this work helps bridge the long-standing divide between predictive performance and mechanistic understanding in rhodopsin spectral tuning. It provides a rational framework that could support the engineering and de novo design of rhodopsins with targeted absorption properties, with direct relevance to their growing applications in optogenetics, neuroscience, and visual science.

## ASSOCIATED CONTENT

### 1. Data Availability Statement

Code, inputs, and raw data to reproduce plots for this work are available on GitHub at https://github.com/Pateldrylab/interpretable-spectral-prediction/.

### 2. Supporting Information

The Supporting Information contains supplementary figures and tables supporting the Methods and Result sections, including dataset composition, residue-numbering and MSA-position mapping, model benchmarking, feature-ablation analysis, and SHAP interpretation. It also provides additional analyses from triplicate MD simulations and QM/MM calculations of protein stability, retinal-pocket geometry, hydration, chromophore interactions, and retinal bond-length alternation.

## AUTHOR INFORMATION

### 1. Author Contributions

S.K.P. and J.S.P. conceptualized the project. S.K.P. conducted the primary research, analyses, visualization, and manuscript preparation. A.N. performed the machine-learning training and hyperparameter optimization. J.S.P. supervised the project and contributed to interpreting the results. All authors reviewed and edited the manuscript.

### 2. Notes

The authors declare no competing financial interest.

## ACKNOWLEDGMENTS

S.K.P. and J.S.P. were supported by the COBRE Research Project Grant to JSP from the National Institute of General Medical Sciences (NIGMS) of the National Institutes of Health (NIH) under Award Number P20GM104420. Computational resources were provided in part by Research Computing and Data Services in the Institute for Interdisciplinary Data Science at University of Idaho. The content is solely the responsibility of the authors and does not necessarily represent the official views of the funding agencies.

