## Supporting Information for "From Sequence to Mechanism: Interpretable Machine Learning and Multiscale Molecular Analysis of Spectral Tuning in Microbial Rhodopsins"

[*]**Corresponding author:** jspatel@uidaho.edu

### Contents



| | | |
|---|---|---|
| **Figure S1.** | Reference structure used for transmembrane residue alignment | 3 |
| **Figure S2.** | Elbow analysis and visualization of K-means clustering | 4 |
| **Figure S3.** | Distribution of microbial rhodopsin sequences across wild-type families in the dataset | 5 |
| **Figure S4.** | Distribution of microbial rhodopsin sequence lengths in the dataset | 6 |
| **Figure S5.** | Distribution of microbial rhodopsin absorption maxima ($\lambda_{max}$) in the dataset | 6 |
| **Figure S6.** | Distribution of $\lambda_{max}$ values in the training and test sets | 7 |
| **Figure S7.** | Comparison of 13 classical machine-learning regressors trained using default hyperparameters | 7 |
| **Figure S8.** | Comparison of 5-fold and 10-fold cross-validation performance for six regression models selected for hyperparameter tuning | 8 |
| **Figure S9.** | Scatter plots comparing experimental and predicted absorption maxima ($\lambda_{max}$) for six regression models trained with optimized hyperparameters | 9 |
| **Figure S10.** | Reverse ablation analysis evaluating the effect of additional chromophore-proximal residues | 9 |
| **Figure S11.** | Backbone root-mean-square deviation (RMSD) of KR2 WT, G153V, and S254M across three independent 1 μs simulations per system | 10 |
| **Figure S12.** | Per-residue Cα root-mean-square fluctuation (RMSF) of WT, G153V, and S254M | 10 |
| **Figure S13.** | Backbone root-mean-square deviation (RMSD) of transmembrane helices H4 (residues 134–159), H6 (residues 197–224), and H7 (residues 236–269) as a function of simulation time | 11 |
| **Figure S14.** | Center-of-mass (COM) distance between transmembrane helices H2 (57-85) and H7 (236-269) as a function of simulation time for WT, G153V, and S254M | 12 |
| **Figure S15.** | Atom-level root-mean-square fluctuation (RMSF) of the retinal chromophore (LYR) | 12 |
| **Figure S16.** | Retinal torsion-angle definitions and distributions of WT KR2, G153V, and S254M | 14 |
| **Figure S17.** | Radius of gyration (Rg) of the retinal chromophore in WT, G153V and S254M | 14 |
| **Figure S18.** | Hydrophobic contact occupancy between the retinal β-ionone ring and neighboring residues in WT, G153V, and S254M | 14 |
| **Table S1.** | Cross-reference of selected multiple sequence alignment (MSA) positions with bacteriorhodopsin and KR2 residue numbering | 15 |
| **Table S2.** | Default hyperparameter settings used to initialize the 13 machine-learning regression models | 15 |
| **Table S3.** | Optimal hyperparameters obtained through grid-search optimization with k-fold cross-validation for six selected machine-learning models | 16 |
| **Table S4.** | Mean absolute error (MAE, nm) of the six optimized models after adding each of the nine chromophore-proximal residues individually (reverse ablation) to the 24-residue baseline | 17 |
| **Table S5.** | SHAP importance of the nine added positions in the reverse ablation XGBoost models (test set) | 18 |
| **Table S6.** | Bond-length alternation (BLA) and local bond-length alternation at the protonated Schiff base ($BLA_{PSB}$) of the retinal chromophore in WT using structures obtained from QM/MM geometry optimization at the B3LYP/6-31G* level. | 18 |
| **Table S7.** | Bond-length alternation (BLA) and local bond-length alternation at the protonated Schiff base ($BLA_{PSB}$) of the retinal chromophore in the G153V mutant using structures obtained from QM/MM geometry optimization at the B3LYP/6-31G* level. | 19 |
| **Table S8.** | Bond-length alternation (BLA) and local bond-length alternation at the protonated Schiff base ($BLA_{PSB}$) of the retinal chromophore in the S254M mutant using structures obtained from QM/MM geometry optimization at the B3LYP/6-31G* level. | 20 |

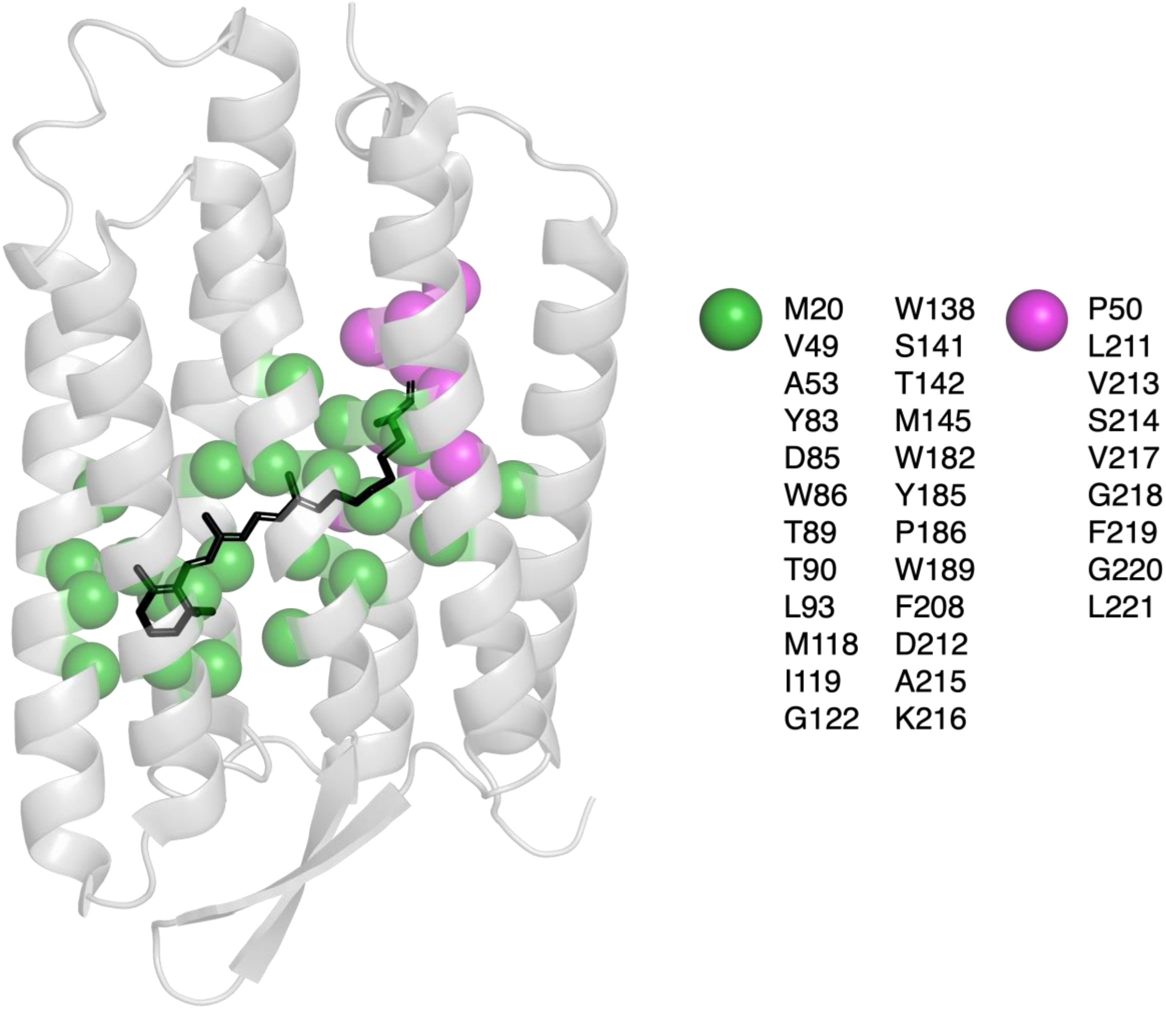


**Figure S1. Reference structure used for transmembrane residue alignment.** A cartoon representation of *Halobacterium salinarum* bacteriorhodopsin (PDB ID: 5ZIM) served as the reference for aligning transmembrane residues with the corresponding positions in the dataset. The retinal chromophore is shown as black sticks. Cα atoms of the 24 residues previously reported to influence the absorption maximum are shown as green spheres, and magenta spheres denote nine additional residues identified within 5 Å of the retinal chromophore to evaluate their contribution to $λ_{max}$ prediction. The structural illustration was generated using PyMOL (The PyMOL Molecular Graphics System, Version 3.1.3, Schrödinger, LLC).

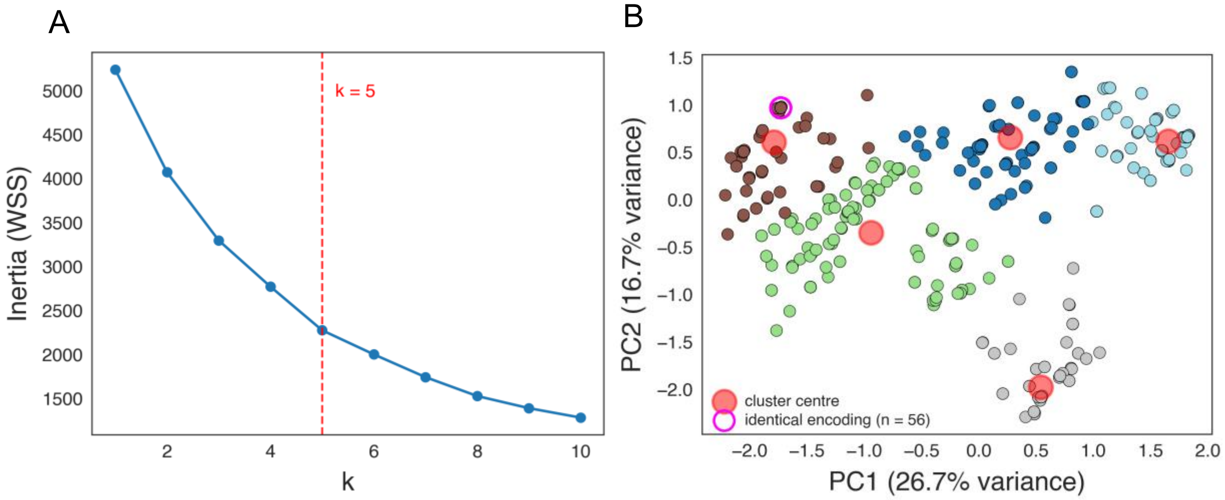


**Figure S2. Elbow analysis and visualization of K-means clustering. (A)** Elbow plot showing the dependence of the within-cluster sum of squares (WSS) on the number of clusters, with the selected number ($k=5$) indicated by a dashed line. **(B)** Two-dimensional PCA projection of the K-means clustering results, with axes labeled by the variance explained by each component. Red circles indicate cluster centers, and magenta circles highlight 56 sequences sharing identical encodings.

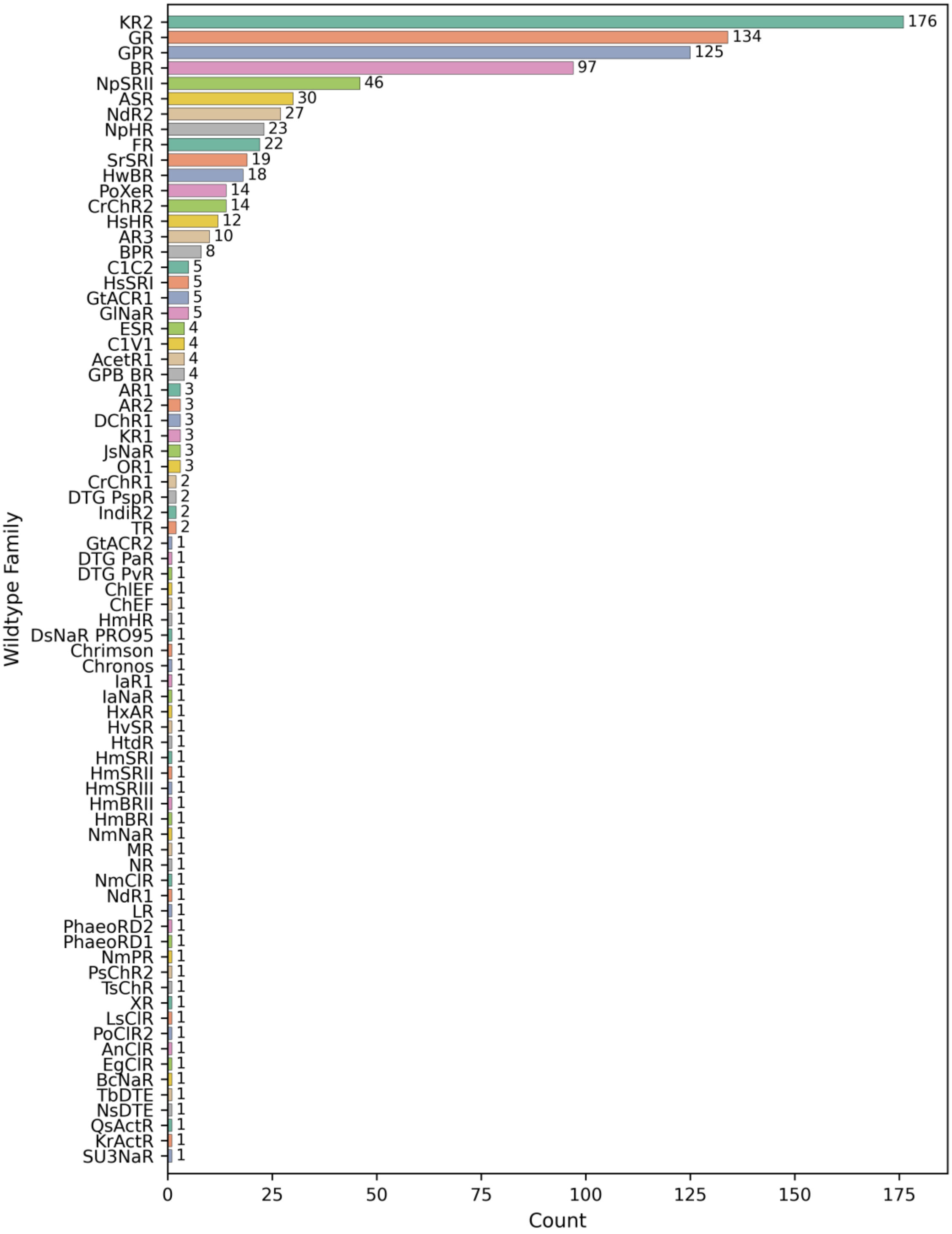


**Figure S3. Distribution of microbial rhodopsin sequences across wild-type families in the dataset.** Bars represent the number of wild-types and variant sequences assigned to each family.

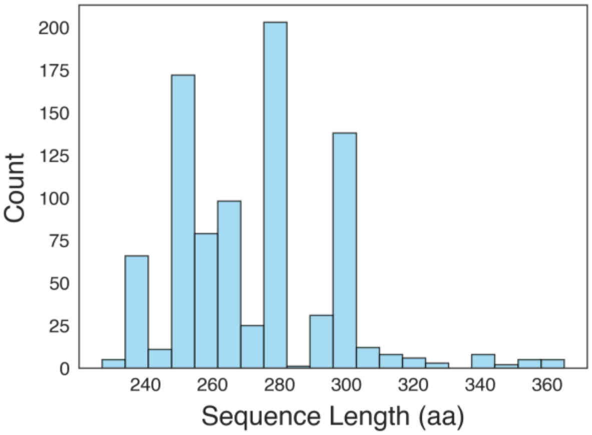


**Figure S4. Distribution of microbial rhodopsin sequence lengths in the dataset.** The histogram shows variation in sequence length, with multiple peaks across different length ranges.

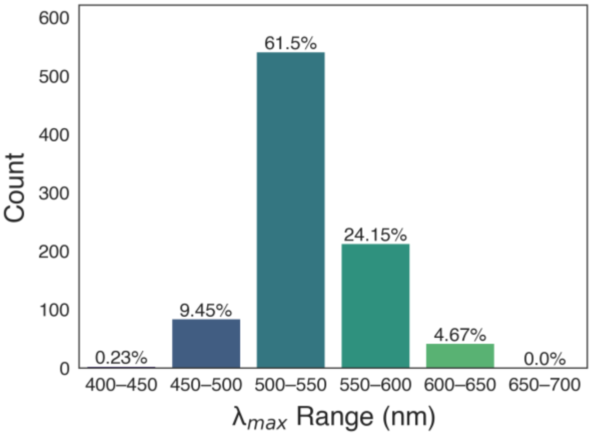


**Figure S5. Distribution of microbial rhodopsin absorption maxima ($\lambda_{max}$) in the dataset.** Bars represent the number of rhodopsins within each wavelength range, with labels indicating the corresponding percentage of the complete dataset.

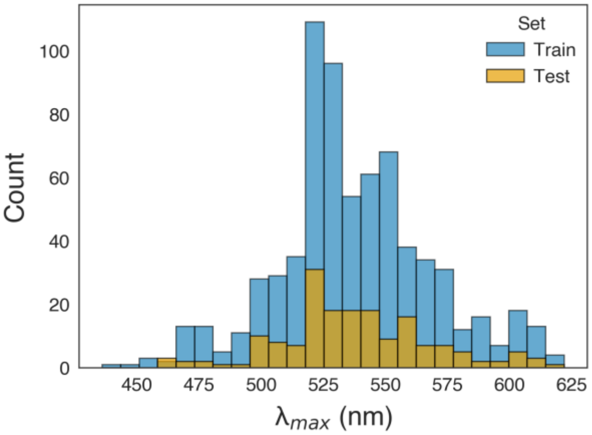


**Figure S6. Distribution of $\lambda_{max}$ values in the training and test sets.** The stratified split strategy maintained representative coverage of the spectral range across both sets.

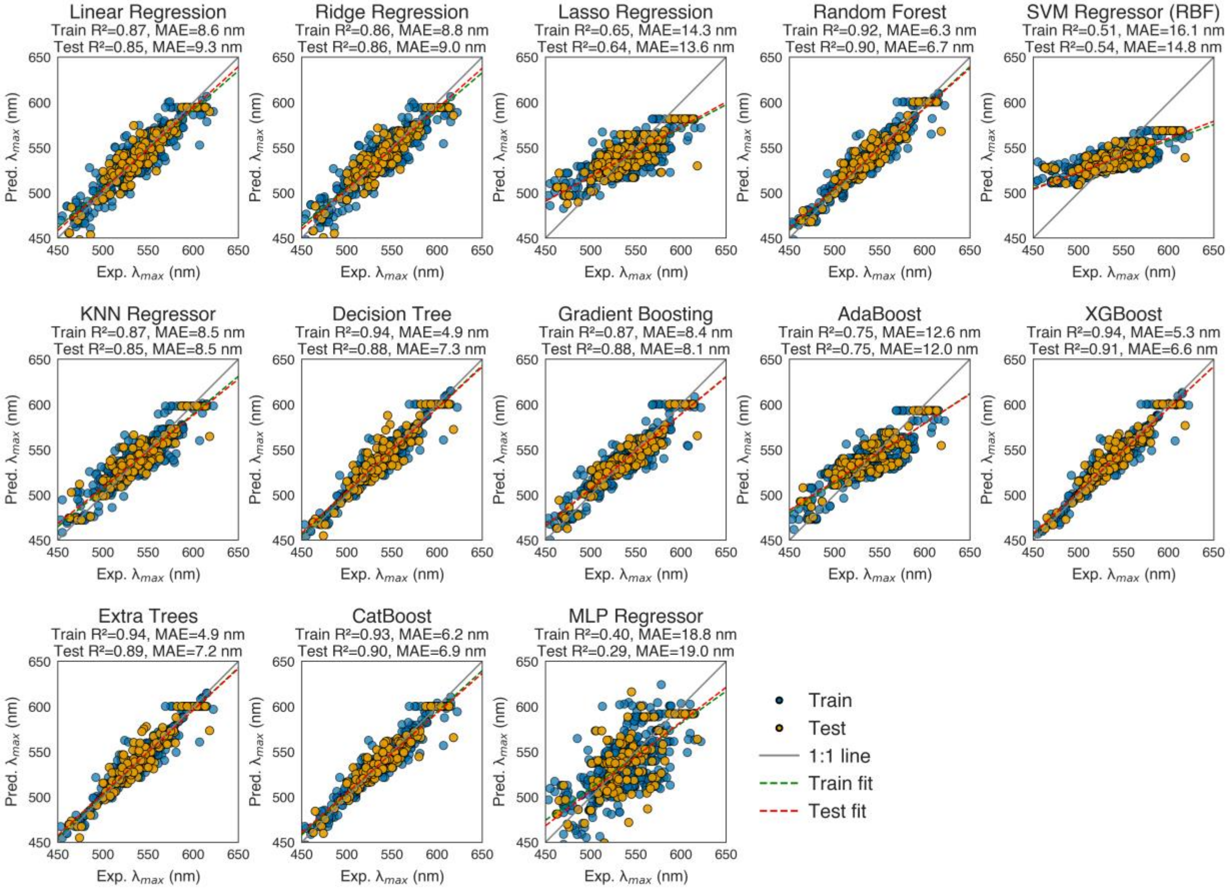


**Figure S7. Comparison of 13 classical machine-learning regressors trained using default hyperparameters.** Baseline model performance was evaluated on the training (blue) and held-out test (orange) sets using the coefficient of determination ($R^2$) and mean absolute error (MAE). Dashed lines represent the fitted regression lines for the training and test sets, and the black diagonal indicates the 1:1 reference line.

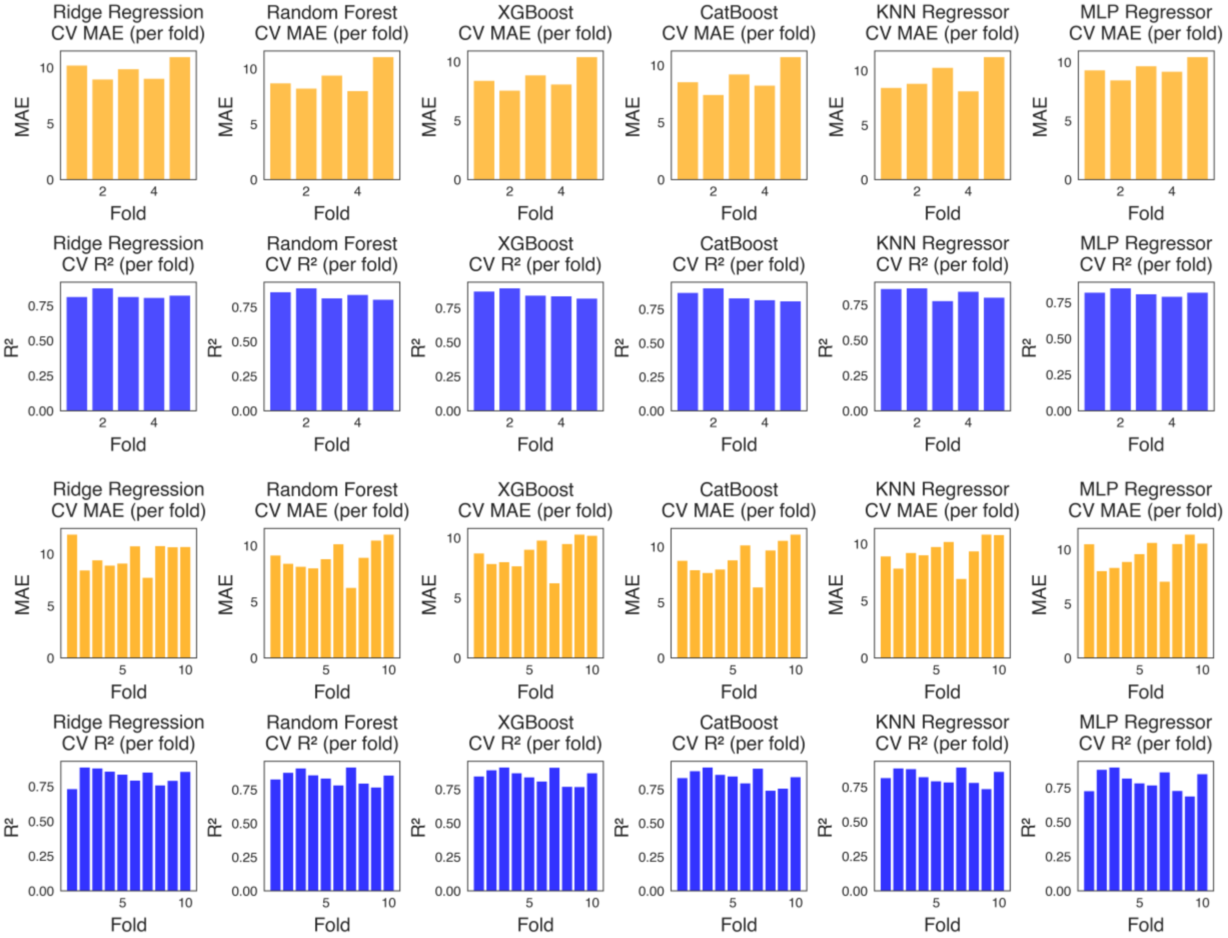


**Figure S8**. **Comparison of 5-fold and 10-fold cross-validation performance for six regression models selected for hyperparameter tuning.** Each pair of bar charts shows the mean absolute error (MAE, orange) and coefficient of determination ($R^2$, blue) across individual folds. The top two rows show 5-fold cross-validation results, and the bottom two rows show 10-fold cross-validation results.

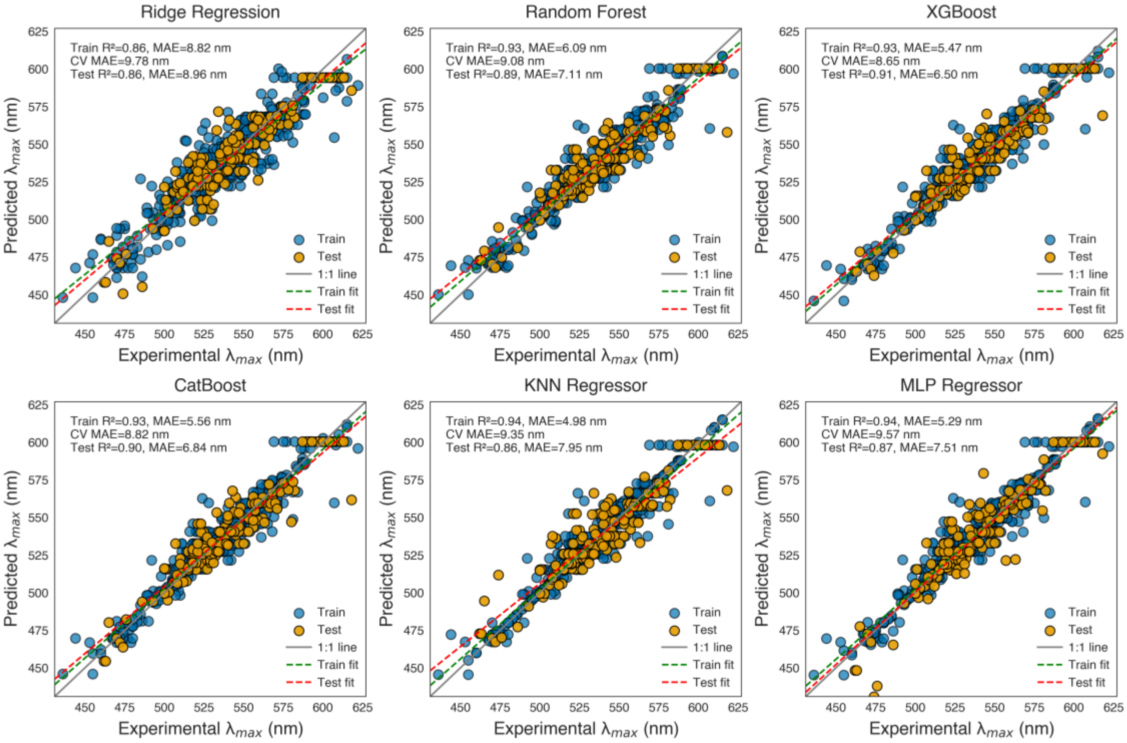



**Figure S9. Scatter plots comparing experimental and predicted absorption maxima ($\lambda_{max}$) for six regression models trained with optimized hyperparameters**. Predictions are shown for the training and test sets, with legends reporting the coefficient of determination ($R^2$), mean absolute error (MAE), and average cross-validation mean absolute error (CV MAE) for each model.

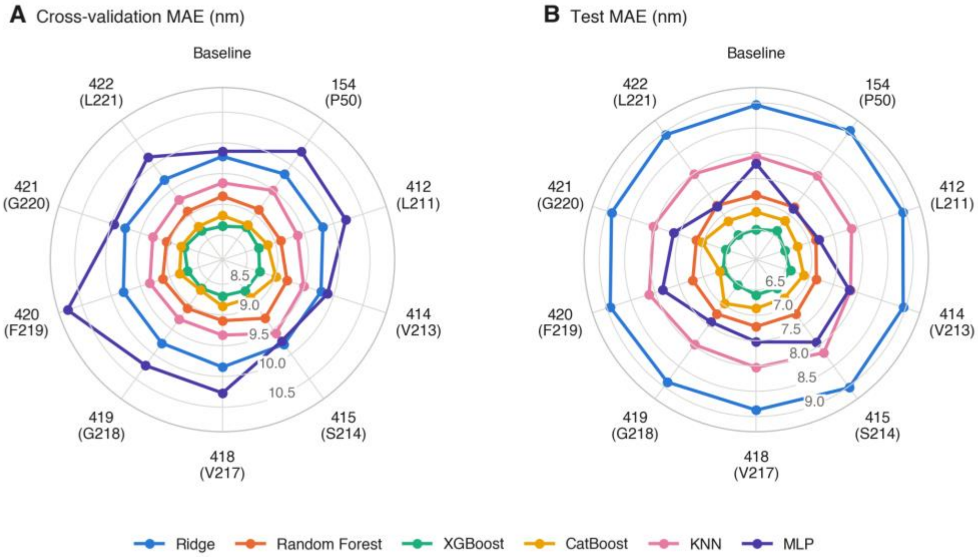



**Figure S10. Reverse ablation analysis evaluating the effect of additional chromophore-proximal residues. (A)** Radar chart showing the 5-fold cross-validation mean absolute error (MAE, nm) of the six optimized machine-learning models when each of the nine additional residues was introduced individually to a baseline model containing the 24 previously identified spectral-tuning residues. **(B)** Corresponding test-set MAE (nm). Each additional residue was evaluated independently and was not cumulatively combined with other additional residues. Residue labels for the additional features follow bacteriorhodopsin (BR; PDB ID: 5ZIM) numbering, as shown in Figure S1. Values closer to the center indicate lower error (in nm); numerical values are listed in Table S4.

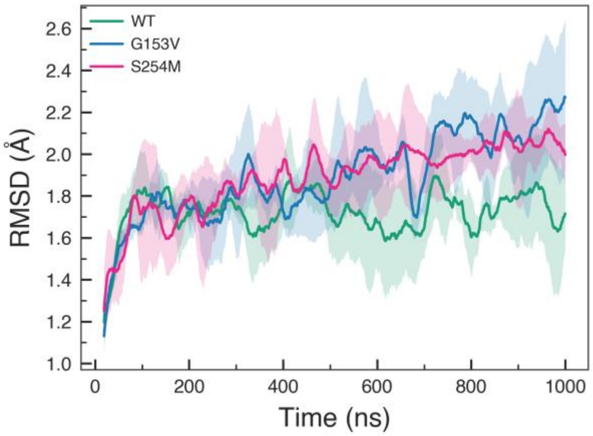


**Figure S11**. **Backbone root-mean-square deviation (RMSD) of KR2 WT, G153V, and S254M across three independent 1 μs simulations per system.** WT, G153V, and S254M are represented in teal green, blue, and magenta, respectively. Solid lines represent the pointwise mean of the 20-frame running-average profiles across the three replicates, and shaded regions indicate ±1 SD among replicates. Running averages were used only for visualization; reported summary statistics were calculated from the unsmoothed RMSD data.

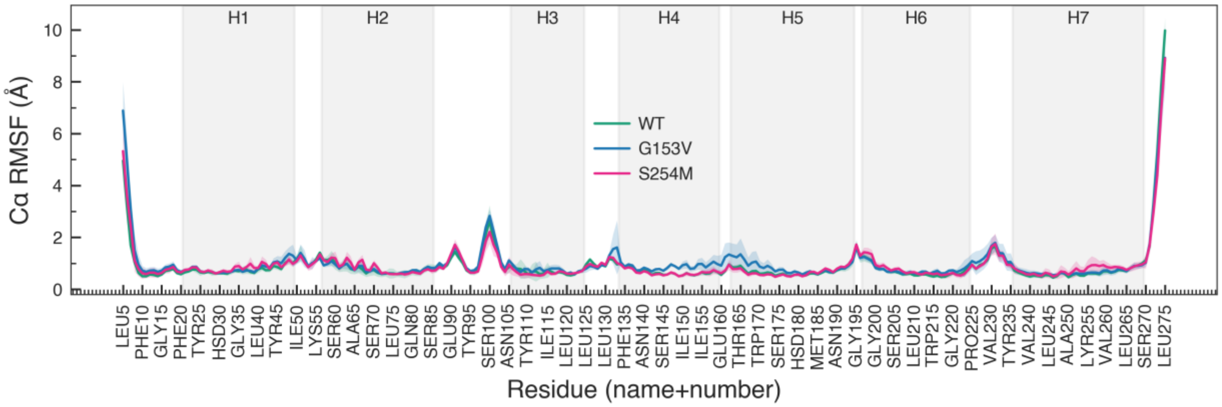


**Figure S12. Per-residue Cα root-mean-square fluctuation (RMSF) of WT, G153V, and S254M**. Residue names and indices are shown along the x-axis, and residues corresponding to the seven transmembrane helices (H1–H7) are highlighted by grey shading. System colors follow Figure S11.

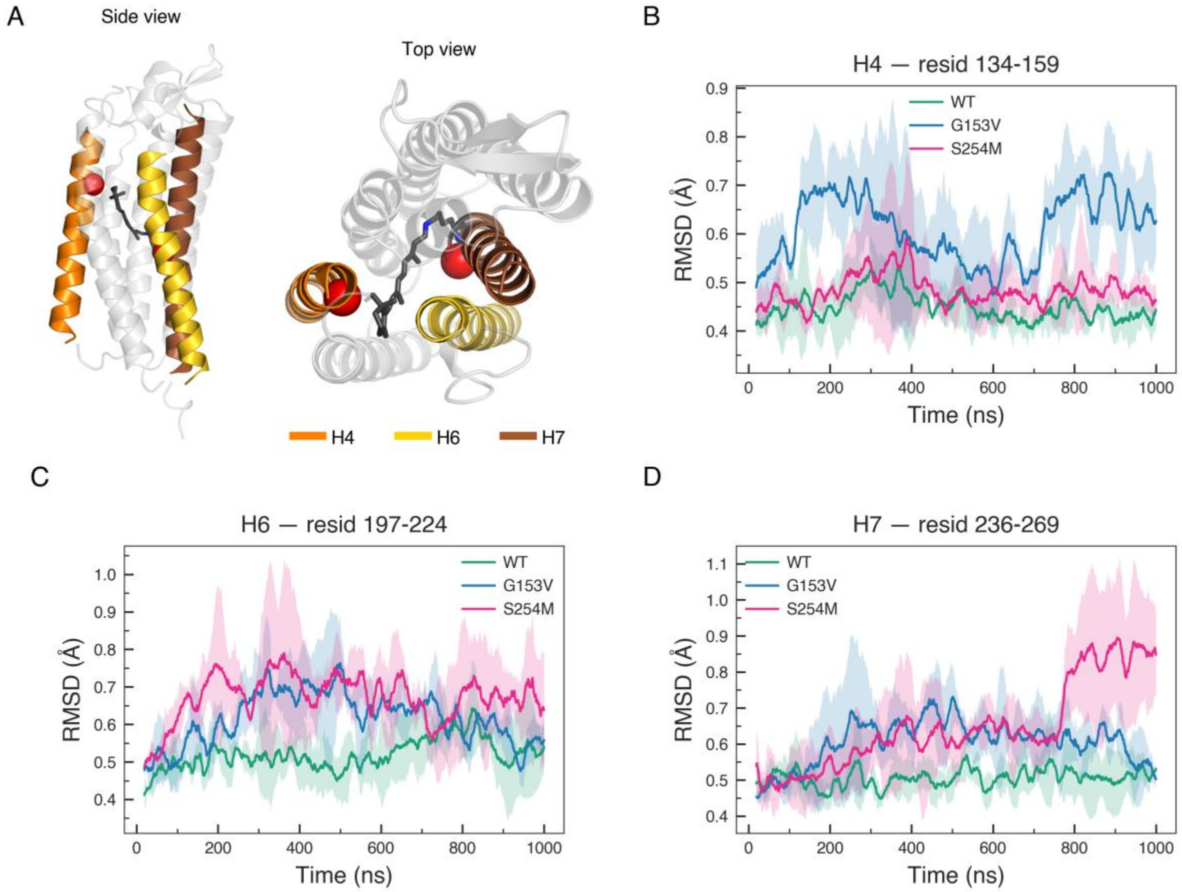


**Figure S13. Backbone root-mean-square deviation (RMSD) of transmembrane helices H4 (residues 134–159), H6 (residues 197–224), and H7 (residues 236–269) as a function of simulation time. (A)** Location of transmembrane helices H4 (orange), H6 (gold), and H7 (brown) in the initial minimized WT structure, shown in side and top views. The retinal chromophore (LYR) is shown as sticks, and the mutation sites G153 and S254 are shown as red spheres. (**B-D**) Helix-specific backbone RMSD profiles for H4, H6 and H7, calculated relative to the initial minimized structure after independently fitting the backbone atoms of each helix. System colors, replicate averaging, and shading follow Figure S11.

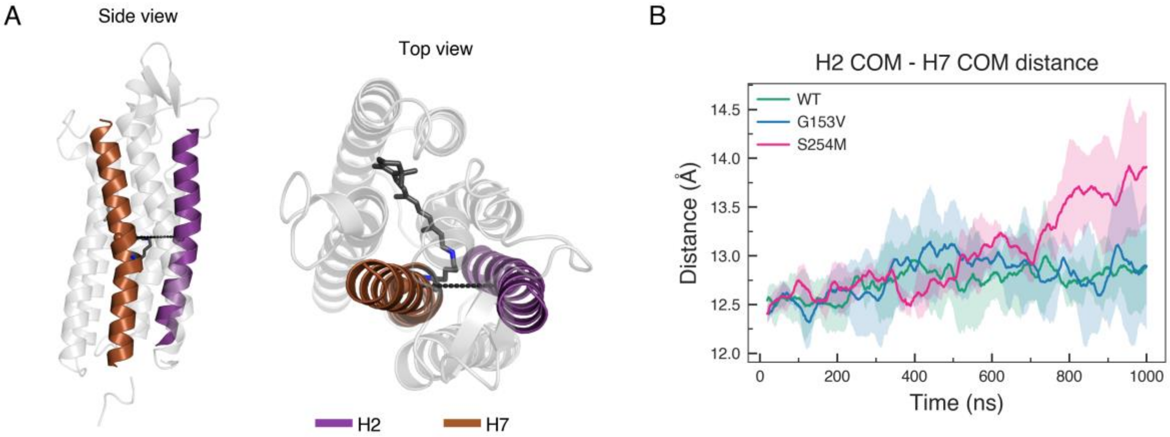


**Figure S14. Center-of-mass (COM) distance between transmembrane helices H2 (residues 57-85) and H7 (residues 236-269) as a function of simulation time for WT, G153V, and S254M. (A)** Transmembrane helices H2 (violet-purple) and H7 (brown) in the initial minimized WT structure, shown in side and top views; the dashed line connects the COM of the two helices, and the retinal chromophore (LYR) is shown as sticks.**(B)** The distance between H2 and H7 was calculated across three independent 1 μs simulations per system. System colors, replicate average, and shading follow Figure S11 and S13.

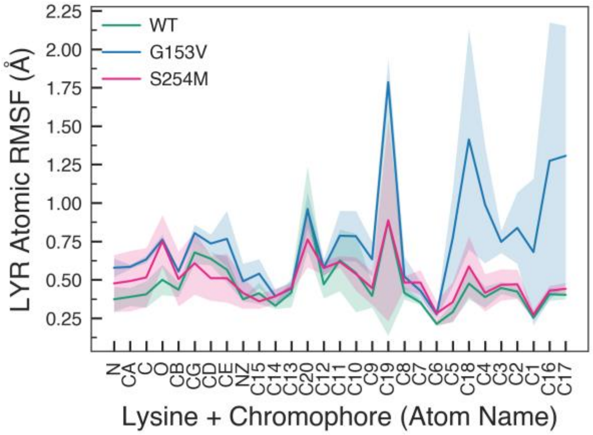


**Figure S15. Atom-level root-mean-square fluctuation (RMSF) of the retinal chromophore (LYR).** RMSF values (Å, y-axis) are plotted for individual LYR heavy atoms (x-axis), ordered from the lysine backbone and side chain through the Schiff base and polyene chain to the β-ionone ring and its methyl groups. RMSF was calculated over each 1 μs simulation. System colors, replicate averaging and shading follow Figure S11.

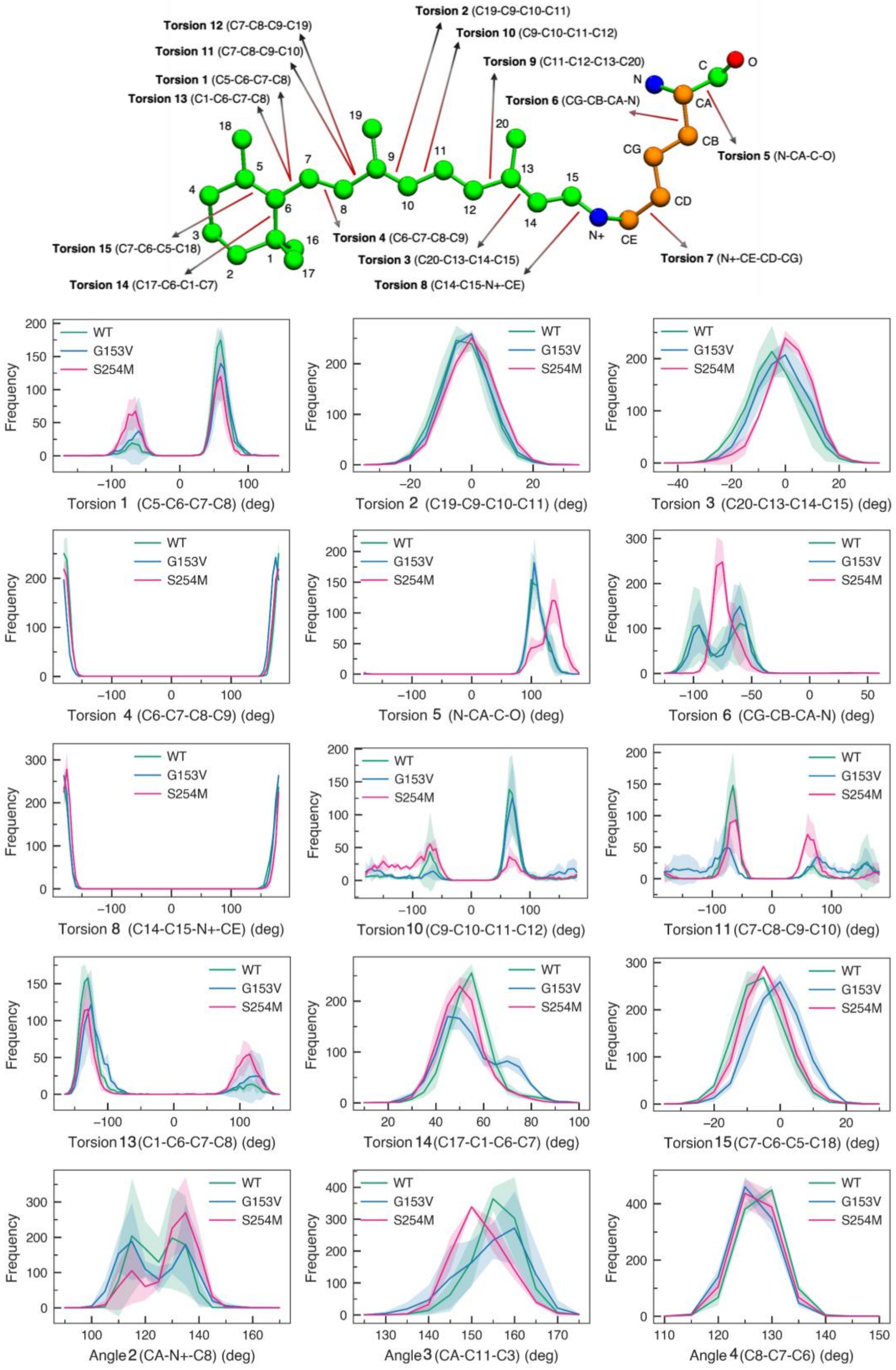

Torsion 12 (C7-C8-C9-C19)
Torsion 11 (C7-C8-C9-C10)
Torsion 1 (C5-C6-C7-C8)
Torsion 13 (C1-C6-C7-C8)
Torsion 2 (C19-C9-C10-C11)
Torsion 10 (C9-C10-C11-C12)
Torsion 9 (C11-C12-C13-C20)
Torsion 6 (CG-CB-CA-N)
Torsion 5 (N-CA-C-O)
Torsion 15 (C7-C6-C5-C18)
Torsion 14 (C17-C6-C1-C7)
Torsion 4 (C6-C7-C8-C9)
Torsion 3 (C20-C13-C14-C15)
Torsion 8 (C14-C15-N+-CE)
Torsion 7 (N+-CE-CD-CG)
1 2 3 4 5 6 7 8 9 10 11 12 13 14 15 16 17 18 19 20
N+ CE CD CG CB CA N C O
Frequency
WT
G153V
S254M
0 50 100 150 200
−100 0 100
Torsion 1 (C5-C6-C7-C8) (deg)
Frequency
WT
G153V
S254M
0 100 200
−20 0 20
Torsion 2 (C19-C9-C10-C11) (deg)
Frequency
WT
G153V
S254M
0 100 200
−40 −20 0 20
Torsion 3 (C20-C13-C14-C15) (deg)
Frequency
WT
G153V
S254M
0 100 200
−100 0 100
Torsion 4 (C6-C7-C8-C9) (deg)
Frequency
WT
G153V
S254M
0 50 100 150 200
−100 0 100
Torsion 5 (N-CA-C-O) (deg)
Frequency
WT
G153V
S254M
0 100 200 300
−100 −50 0 50
Torsion 6 (CG-CB-CA-N) (deg)
Frequency
WT
G153V
S254M
0 100 200 300
−100 0 100
Torsion 8 (C14-C15-N+-CE) (deg)
Frequency
WT
G153V
S254M
0 50 100 150 200
−100 0 100
Torsion 10 (C9-C10-C11-C12) (deg)
Frequency
WT
G153V
S254M
0 50 100 150 200
−100 0 100
Torsion 11 (C7-C8-C9-C10) (deg)
Frequency
WT
G153V
S254M
0 50 100 150
−100 0 100
Torsion 13 (C1-C6-C7-C8) (deg)
Frequency
WT
G153V
S254M
0 100 200
20 40 60 80 100
Torsion 14 (C17-C1-C6-C7) (deg)
Frequency
WT
G153V
S254M
0 100 200 300
−20 0 20
Torsion 15 (C7-C6-C5-C18) (deg)
Frequency
WT
G153V
S254M
0 100 200 300
100 120 140 160
Angle 2 (CA-N+-C8) (deg)
Frequency
WT
G153V
S254M
0 100 200 300 400
130 140 150 160 170
Angle 3 (CA-C11-C3) (deg)
Frequency
WT
G153V
S254M
0 200 400
110 120 130 140 150
Angle 4 (C8-C7-C6) (deg)

**Figure S16. Retinal torsion-angle definitions and distributions of WT KR2, G153V, and S254M.** The **top** panel shows the all-*trans*-retinal chromophore with the non-redundant dihedral and geometric angles annotated. The **bottom** panels show the frequency distributions of the retinal torsion angles for WT (teal green), G153V (blue), and S254M (magenta) using a fixed bin width of 5°. Lines represent the mean across three independent 1 μs simulations per system, and shaded regions indicate ±1 SD among replicates.

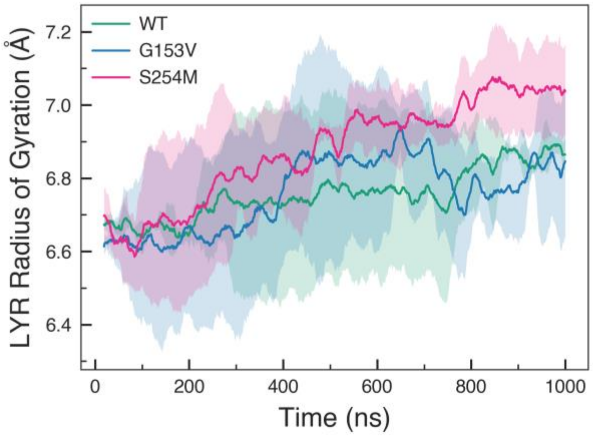


**Figure S17. Radius of gyration (Rg) of the retinal chromophore in WT, G153V, and S254M.** The analysis compares changes in retinal Rg over the 1 μs simulations as a measure of chromophore compactness. System colors, replicate averaging, and shading follows Figure S11.

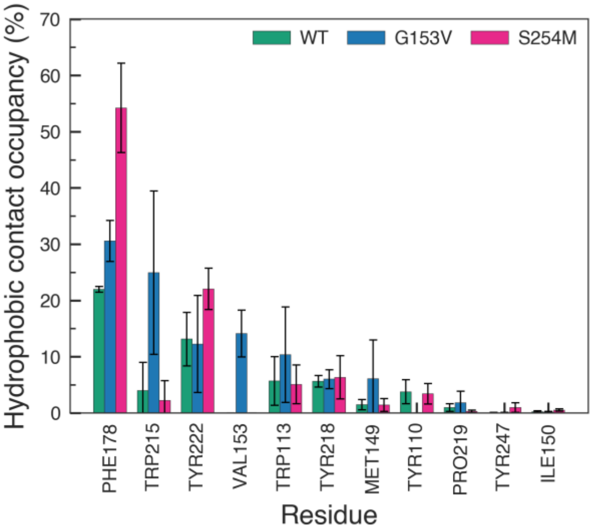


**Figure S18. Hydrophobic contact occupancy between the retinal β-ionone ring and neighboring residues in WT, G153V, and S254M**. Residues are shown along the x-axis, and hydrophobic contact occupancy (%) is shown on the y-axis, calculated as the percentage of simulation frames in which each residue formed a hydrophobic contact with the β-ionone ring within 3.5 Å.

**Table S1.** Cross-reference of selected multiple sequence alignment (MSA) positions with bacteriorhodopsin and KR2 residue numbering. Each MSA position is mapped to the corresponding native residue in bacteriorhodopsin (BR; PDB ID: 5ZIM) and KR2 (PDB ID: 3X3C).

| Native BR residue | Native KR2 residue | *MSA column* | Native BR residue | Native KR2 residue | *MSA column* | Native BR residue | Native KR2 residue | *MSA column* |
|---|---|---|---|---|---|---|---|---|
| M20 | M39 | *124* | I119 | I150 | *261* | L211 | A250 | *412* |
| V49 | M68 | *153* | G122 | **G153** | ***264*** | D212 | D251 | *413* |
| P50 | V69 | *154* | W138 | G170 | *289* | V213 | V252 | *414* |
| A53 | F72 | *157* | S141 | S174 | *292* | S214 | S253 | *415* |
| Y83 | Y110 | *203* | T142 | S175 | *293* | A215 | **S254** | ***416*** |
| D85 | N112 | *205* | M145 | F178 | *296* | K216 | K255 | *417* |
| W86 | W113 | *206* | W182 | W215 | *374* | V217 | V256 | *418* |
| T89 | D116 | *209* | Y185 | Y218 | *377* | G218 | I257 | *419* |
| T90 | V117 | *210* | P186 | P219 | *378* | F219 | Y258 | *420* |
| L93 | L120 | *213* | W189 | Y222 | *381* | G220 | G259 | *421* |
| M118 | M149 | *260* | F208 | Y247 | *409* | L221 | V260 | *422* |

### The KR2 residues G153 and S254 selected for mutational analysis, together with their corresponding MSA positions, are shown in bold.

**Table S2.** Default hyperparameter settings used to initialize the 13 machine-learning regression models. These settings were used as a consistent baseline for comparing model performance in $\lambda_{max}$ prediction and selecting models for subsequent evaluation.

| Model | Default hyperparameters |
|---|---|
| Linear Regression | copy_X=TRUE, fit_intercept=TRUE, positive=FALSE, tol= 1.00-E-06 |
| Ridge Regression | copy_X=TRUE, fit_intercept=TRUE, positive=FALSE, solver=auto, tol= 0.0001 |
| Lasso Regression | alpha=1, copy_X=TRUE, max_iter=5000, fit_intercept=TRUE, positive=FALSE, precompute=FALSE, selection=cyclic, warm_start=FALSE |
| Random Forest | bootstrap=TRUE, ccp_alpha=0, criterion=squared_error, max_features=1.0, min_impurity_decrease=0, min_samples_leaf=1, min_samples_split=2, min_weight_fraction_leaf=0, n_estimators=100, oob_score=FALSE, verbose=0, warm_start=FALSE |
| SVM Regressor | C=1, cache_size=200, coef0=0, degree=3, epsilon=0.1, gamma=scale, kernel=rbf, max_iter=-1, shrinking=TRUE, tol=0.001, verbose=FALSE |
| KNN Regressor | algorithm=auto, leaf_size=30, metric=minkowski, n_neighbors=5, p=2, weights=uniform |
| Decision Tree | ccp_alpha=0, criterion=squared_error, min_impurity_decrease=0, min_sample_leaf=1, min_samples_split=2, min_weight_fraction_leaf=0, splitter=best |
| Gradient Boosting | alpha=0.9, ccp_alpha=0, criterion=friedman_mse, learning_rate=0.1, loss=squared_error, max_depth=3, min_impurity_decrease=0, |

| | |
|---|---|
| | min_sample_leaf=1, min_samples_split=2, min_weight_fraction_leaf=0, n_estimators=100, subsample=1, tol=0.0001, validation_fraction=0.1, verbose=0, warm_start=FALSE |
| AdaBoost | learning_rate=1, loss=linear, n_estimators=50 |
| XGBoost | objective=reg:squarederror, enable_categorical=FALSE |
| Extra Trees | bootstrap=FALSE, ccp_alpha=0, criterion=squared_error, max_features=1, min_impurity_decrease=0, min_samples_leaf=1, min_samples_split=2, min_weight_fraction_leaf=0, n_estimators=100, oob_score=FALSE, verbose=0, warm_start=FALSE |
| CatBoost | loss_function=RMSE, verbose=0 |
| MLP Regressor | activation=relu, alpha=0.0001, batch_size=auto, beta_1=0.9, beta_2=0.999, early_stopping=FALSE, epsilon=1.00E-08, hidden_layer_sizes=(100,), learning_rate=constant, learning_rate_init=0.001, loss=squared_error, max_fun=15000, max_iter=500, momentum=0.9, n_iter_no_change=10, nesterovs_momentum=TRUE, power_t=0.5, shuffle=TRUE, solver=adam, tol=0.0001, validation_fraction=0.1, verbose=0, warm_start=FALSE |

### Parameters not listed were left at their default values as implemented in the respective libraries.

**Table S3.** Optimal hyperparameters obtained through grid-search optimization with *k*-fold cross-validation for six selected machine-learning models.

| Model | Hyperparameter | Optimized value |
|---|---|---|
| Ridge Regression | alpha | 1 |
| Random Forest | max_depth | null |
| | max_features | log2 |
| | min_samples_leaf | 1 |
| | min_samples_split | 2 |
| | n_estimators | 100 |
| XGBoost | colsample_bytree | 0.7 |
| | learning_rate | 0.05 |
| | max_depth | 10 |
| | n_estimators | 500 |
| | reg_alpha | 0 |
| | reg_lambda | 10 |
| | subsample | 1.0 |
| CatBoost | depth | 8 |
| | iterations | 1000 |
| | l2_leaf_reg | 9 |
| | learning_rate | 0.1 |
| KNN Regressor | metric | manhattan |
| | n_neighbors | 5 |
| | weights | distance |
| MLP Regressor | activation | relu |
| | alpha | 0.001 |

| | | |
|---|---|---|
| | hidden_layer_sizes<br>learning_rate<br>learning_rate_init<br>max_iter<br>solver | [50, 100, 50]<br>adaptive<br>0.0005<br>500<br>lbfgs |

### Hyperparameters not listed were retained at their default values. Grid-search optimization was performed using 5-fold cross-validation.

**Table S4.** Mean absolute error (MAE, nm) of the six optimized models after adding each of the nine chromophore-proximal residues individually (*reverse ablation*) to the 24-residue baseline. All 21 one-hot columns of the added residue were appended to the 70 baseline features (91 features); the training/test split, cross-validation folds, and hyperparameters were kept fixed.

**A. 5-fold cross-validation MAE**

| Added residue (alignment column) | Ridge | RF | XGBoost | CatBoost | KNN | MLP |
|---|---|---|---|---|---|---|
| Baseline (24 residues) | 9.78 | 9.13 | 8.65 | 8.82 | 9.35 | 9.86 |
| P50 (154) | 9.82 | **9.11** | 8.75 | **8.80** | 9.49 | 10.28 |
| L211 (412) | 9.82 | **9.10** | 8.72 | 8.88 | 9.38 | 10.21 |
| V213 (414) | 9.79 | 9.20 | 8.74 | 9.01 | 9.49 | 9.90 |
| S214 (415) | 9.80 | 9.28 | 8.73 | 8.87 | 9.58 | **9.74** |
| V217 (418) | 9.85 | **9.09** | 8.69 | 8.86 | **9.33** | 10.27 |
| G218 (419) | 9.78 | **9.08** | 8.68 | **8.71** | **9.30** | 10.23 |
| F219 (420) | 9.79 | **9.12** | 8.70 | 8.83 | **9.34** | 10.75 |
| G220 (421) | **9.77** | **9.06** | 8.75 | **8.81** | **9.29** | 9.96 |
| L221 (422) | **9.71** | **9.07** | 8.68 | **8.77** | **9.30** | 10.16 |

### Bold values are lower than the baseline.

**B. Test-set MAE**

| Added residue (alignment column) | Ridge | RF | XGBoost | CatBoost | KNN | MLP |
|---|---|---|---|---|---|---|
| Baseline (24 residues) | 8.96 | 7.18 | 6.50 | 6.84 | 7.95 | 7.80 |
| P50 (154) | 9.05 | 7.18 | 6.60 | 6.86 | 7.95 | **7.15** |
| L211 (412) | **8.94** | **7.14** | **6.49** | **6.76** | **7.88** | **7.20** |
| V213 (414) | **8.95** | **7.15** | 6.61 | 6.89 | **7.86** | 7.83 |
| S214 (415) | 9.03 | 7.23 | 6.60 | **6.84** | 8.17 | 7.92 |
| V217 (418) | **8.87** | 7.22 | 6.60 | 6.86 | 8.03 | **7.53** |
| G218 (419) | **8.89** | 7.22 | 6.52 | 6.97 | 7.98 | **7.42** |
| F219 (420) | **8.93** | 7.22 | 6.59 | **6.65** | 8.12 | 7.85 |
| G220 (421) | **8.90** | **7.14** | 6.54 | 7.03 | 8.03 | **7.62** |
| L221 (422) | **8.95** | 7.22 | 6.50 | 6.84 | 7.99 | **7.20** |

### Bold values are lower than the baseline.

### All six models in this table were trained with random seed 0. Because the RF and MLP runs reported in the main text were produced before the seed was fixed for these two algorithms, the RF and MLP baselines here (retrained with seed 0) differ slightly from the main-text values; the Ridge, XGBoost, CatBoost and KNN baselines are identical.

**Table S5.** SHAP importance of the nine added positions in the reverse-ablation XGBoost models (test set).

| Added position (BR residue) | Highest-ranked feature | Rank (of 91) | Mean \|SHAP\| (nm) | Other features in top 20 (rank) |
| --- | --- | --- | --- | --- |
| 154 (P50) | P154 | 12 | 1.54 | S154 (19) |
| 412 (L211) | A412 | 12 | 1.66 | – |
| 414 (V213) | A414 | 22 | 0.66 | – |
| 415 (S214) | S415 | 16 | 0.94 | – |
| 418 (V217) | P418 | 23 | 0.56 | – |
| 419 (G218) | V419 | 21 | 0.58 | – |
| 420 (F219) | F420 | 27 | 0.46 | – |
| 421 (G220) | G421 | 27 | 0.44 | – |
| 422 (L221) | I422 | 36 | 0.28 | – |

### Each row represents a separate XGBoost model (24 residues + one added position, 91 features) trained using the hyperparameters of the final model (random seed 0). SHAP values were computed with *TreeExplainer* on the 176 test sequences, and features were ranked by mean absolute SHAP value (rank 1 = most important). Feature names follow the alignment-column convention (e.g., P154 = proline at alignment column 154). A dash (–) indicates that no other feature from the added position ranked among top 20 features.

**Table S6.** Bond-length alternation (BLA) and local bond-length alternation at the protonated Schiff base ($BLA_{PSB}$) of the retinal chromophore in WT using structures obtained from QM/MM geometry optimization at the B3LYP/6-31G* level.

| Bond | **WT** | | | |
| --- | --- | --- | --- | --- |
| Double Bonds | Rep1.1 | Rep2.1 | Rep3.1 | Rep3.2 |
| C5=C6 | 1.362 | 1.361 | 1.360 | 1.363 |
| C7=C8 | 1.363 | 1.349 | 1.346 | 1.353 |
| C9=C10 | 1.377 | 1.367 | 1.359 | 1.371 |
| C11=C12 | 1.368 | 1.363 | 1.353 | 1.365 |
| C13=C14 | 1.375 | 1.378 | 1.371 | 1.376 |
| C15=N+ | 1.308 | 1.310 | 1.304 | 1.305 |
| Single Bonds | | | | |
| C6-C7 | 1.459 | 1.461 | 1.472 | 1.471 |
| C8-C9 | 1.454 | 1.449 | 1.471 | 1.465 |
| C10-C11 | 1.442 | 1.430 | 1.458 | 1.443 |
| C12-C13 | 1.441 | 1.437 | 1.457 | 1.444 |
| C14-C15 | 1.419 | 1.413 | 1.423 | 1.415 |

| | | | | |
|---|---|---|---|---|
| Calculated Values | | | | |
| Avg. C=C | 1.369 | 1.364 | 1.358 | 1.366 |
| Avg. C-C | 1.443 | 1.438 | 1.456 | 1.448 |
| BLA (Å) | 0.074 | 0.074 | 0.098 | 0.082 |
| $BLA_{PSB}$ (Å) | 0.111 | 0.103 | 0.119 | 0.110 |

### Bond lengths (Å) were measured from the QM/MM-optimized structures and rounded to three decimal places. BLA is calculated as the difference between the average single bond (C-C) and average double bond (C=C) lengths along the retinal conjugated polyene chain. $BLA_{PSB}$ is calculated as the difference between the C14–C15 and $C15=N^+$ bond lengths. All subsequent calculations, including means and SDs, were performed without intermediate rounding, and final values are reported to three decimal places.

**Table S7.** Bond-length alternation (BLA) and local bond-length alternation at the protonated Schiff base ($BLA_{PSB}$) of the retinal chromophore in the G153V mutant using structures obtained from QM/MM geometry optimization at the B3LYP/6-31G* level.

| Bond | **G153V** | | | | | | | | | |
|---|---|---|---|---|---|---|---|---|---|---|
| Double Bonds | Rep1.1 | Rep1.2 | Rep1.3 | Rep1.4 | Rep1.5 | Rep1.6 | Rep2.1 | Rep2.2 | Rep3.1 | Rep3.2 |
| C5=C6 | 1.356 | 1.345 | 1.354 | 1.357 | 1.354 | 1.349 | 1.347 | 1.356 | 1.356 | 1.357 |
| C7=C8 | 1.341 | 1.339 | 1.342 | 1.351 | 1.345 | 1.341 | 1.339 | 1.341 | 1.356 | 1.353 |
| C9=C10 | 1.355 | 1.352 | 1.356 | 1.354 | 1.357 | 1.353 | 1.350 | 1.352 | 1.368 | 1.364 |
| C11=C12 | 1.351 | 1.356 | 1.348 | 1.354 | 1.349 | 1.351 | 1.354 | 1.349 | 1.356 | 1.352 |
| C13=C14 | 1.367 | 1.370 | 1.361 | 1.363 | 1.369 | 1.362 | 1.370 | 1.366 | 1.375 | 1.372 |
| C15=N+ | 1.301 | 1.303 | 1.301 | 1.296 | 1.297 | 1.299 | 1.298 | 1.300 | 1.305 | 1.303 |
| Single Bonds | | | | | | | | | | |
| C6-C7 | 1.476 | 1.480 | 1.472 | 1.460 | 1.476 | 1.488 | 1.482 | 1.472 | 1.476 | 1.470 |
| C8-C9 | 1.472 | 1.462 | 1.471 | 1.462 | 1.477 | 1.475 | 1.477 | 1.474 | 1.463 | 1.459 |
| C10-C11 | 1.463 | 1.450 | 1.462 | 1.441 | 1.465 | 1.460 | 1.458 | 1.461 | 1.449 | 1.450 |
| C12-C13 | 1.463 | 1.450 | 1.466 | 1.449 | 1.465 | 1.466 | 1.455 | 1.454 | 1.455 | 1.455 |
| C14-C15 | 1.429 | 1.418 | 1.430 | 1.429 | 1.433 | 1.435 | 1.426 | 1.417 | 1.421 | 1.419 |
| Calculated Values | | | | | | | | | | |
| Avg. C=C | 1.354 | 1.352 | 1.352 | 1.356 | 1.355 | 1.351 | 1.352 | 1.353 | 1.362 | 1.360 |
| Avg. C-C | 1.461 | 1.452 | 1.460 | 1.448 | 1.463 | 1.465 | 1.460 | 1.456 | 1.453 | 1.451 |
| BLA (Å) | 0.107 | 0.100 | 0.108 | 0.092 | 0.108 | 0.114 | 0.108 | 0.103 | 0.091 | 0.091 |
| $BLA_{PSB}$ (Å) | 0.128 | 0.115 | 0.129 | 0.133 | 0.136 | 0.136 | 0.128 | 0.117 | 0.116 | 0.116 |

### Bond lengths (Å) were measured from the QM/MM-optimized structures and rounded to three decimal places. BLA is calculated as the difference between the average single bond (C-C) and average double bond (C=C) lengths along the retinal conjugated polyene chain. $BLA_{PSB}$ is calculated as the difference between the C14–C15 and $C15=N^+$ bond lengths. All subsequent calculations, including means and SDs, were performed without intermediate rounding, and final values are reported to three decimal places.

**Table S8.** Bond-length alternation (BLA) and local bond-length alternation at the protonated Schiff base ($BLA_{PSB}$) of the retinal chromophore in the S254M mutant using structures obtained from QM/MM geometry optimization at the B3LYP/6-31G* level.

| Bond | **S254M** | | | | |
| --- | --- | --- | --- | --- | --- |
| Double Bonds | Rep1.1 | Rep1.2 | Rep2 | Rep3.1 | Rep3.2 |
| C5=C6 | 1.360 | 1.361 | 1.357 | 1.362 | 1.362 |
| C7=C8 | 1.354 | 1.359 | 1.354 | 1.350 | 1.353 |
| C9=C10 | 1.371 | 1.372 | 1.373 | 1.364 | 1.369 |
| C11=C12 | 1.366 | 1.367 | 1.367 | 1.36 | 1.361 |
| C13=C14 | 1.38 | 1.374 | 1.381 | 1.368 | 1.374 |
| C15=N+ | 1.307 | 1.309 | 1.308 | 1.310 | 1.310 |
| Single Bonds | | | | | |
| C6-C7 | 1.476 | 1.462 | 1.459 | 1.466 | 1.468 |
| C8-C9 | 1.465 | 1.451 | 1.455 | 1.461 | 1.459 |
| C10-C11 | 1.442 | 1.438 | 1.431 | 1.438 | 1.438 |
| C12-C13 | 1.448 | 1.440 | 1.439 | 1.446 | 1.442 |
| C14-C15 | 1.420 | 1.420 | 1.410 | 1.422 | 1.414 |
| Calculated Values | | | | | |
| Avg. C=C | 1.366 | 1.367 | 1.366 | 1.361 | 1.364 |
| Avg. C-C | 1.450 | 1.442 | 1.439 | 1.447 | 1.444 |
| BLA (Å) | 0.084 | 0.076 | 0.072 | 0.086 | 0.080 |
| $BLA_{PSB}$ (Å) | 0.113 | 0.111 | 0.102 | 0.112 | 0.104 |

### Bond lengths (Å) were measured from the QM/MM-optimized structures and rounded to three decimal places. BLA is calculated as the difference between the average single bond (C-C) and average double bond (C=C) lengths along the retinal conjugated polyene chain. $BLA_{PSB}$ is calculated as the difference between the C14–C15 and $C15=N^+$ bond lengths. All subsequent calculations, including means and SDs, were performed without intermediate rounding, and final values are reported to three decimal places.
